# Fewer than 1 in 10 papers report antibody staining completely enough to repeat it: an audit of methods reproducibility in 1,200 papers in cancer biology, immunology and neuroscience

**DOI:** 10.64898/2026.12.22.774845

**Authors:** Amit Benbenishty, Rami Benbenishty

## Abstract

**Background:** A published method can be repeated only if the report says how it was done. Reporting standards for antibodies ask which antibody was used, not how it was used. The research question of this study is whether published manuscripts contain enough information to enable replication of the antibody-related methods.

**Methods:** We audited 1,200 open-access papers published from 2021 to 2025 in cancer biology, immunology and neuroscience (400 per field, stratified random samples within 60 leading journals), covering 3,649 staining protocols and 20,004 primary antibodies in five techniques. A language model read every paper under a frozen codebook, tying each value to a verbatim sentence of the paper. Its reading, validated against blind human coding of 30 papers, made fewer catalogue-number errors than the human coder. Every statistic was computed by script, and the headline estimates were recomputed in a second statistical package.

**Results:** Only 7.9% of papers identified every primary antibody and reported every protocol completely enough to repeat it, from 2.5% in cancer to 16.2% in neuroscience. A protocol specified conditions for only half of its applicable steps, while 69.1% of primary antibodies were identified, almost always by catalogue number; only 13.3% carried a resolvable Research Resource Identifier. Journal requirements to identify antibodies were associated with higher odds of identification (odds ratio 3.48), but journal requirements were not associated with more complete protocols.

**Conclusions:** Papers report which antibody they used far more completely than how they used it, in line with what standards and journals ask for. A reporting standard for protocols and model-based checks with evidence sentences could close the gap. We release the extraction rules as an open-source checker to help authors and journals ensure complete reporting and support replication.

## Introduction

A finding is useful beyond the laboratory that produced it only if it holds when others repeat the work. Freedman et al. (2015) estimated that more than half of preclinical research in the United States is not reproducible, so that roughly US$28 billion a year is spent on work whose findings cannot be relied on. Indeed, two pharmaceutical companies could confirm few of the published findings they tried to build on: Amgen confirmed the findings of 6 of 53 landmark papers in preclinical cancer research (Begley and Ellis, 2012), and Bayer’s in-house work fully reproduced the published data in only 20 to 25% of 67 projects (Prinz et al., 2011). In a survey of 1,576 researchers, more than 70% had tried and failed to reproduce another scientist’s experiments (Baker, 2016). Additionally, when the Reproducibility Project: Cancer Biology set out to repeat 193 experiments from high-impact cancer papers, it found that none were described in enough detail to design a replication from the paper alone, and even with further information from the original authors, it could repeat only 50 (Errington et al., 2021). As a scoping report for the European Commission put it, “innovation points out paths that are possible while replication points out paths that are likely; progress relies on both” (Baker et al., 2020).

Goodman et al. (2016) distinguish three kinds of reproducibility: of methods, of results and of inferences. This study concerns *methods reproducibility*: whether a published report gives enough detail for its procedures to be repeated, which Stark (2018) called “preproducibility”. It is a precondition for the others, because a result cannot be tested by replication if the procedure that produced it is unclear.

Antibodies are among the most widely used reagents in biology; more than six million different antibodies are now on the market, and about half are thought to fail basic standards of characterisation, at an estimated cost of US$0.4 to 1.8 billion a year in the United States (Kahn et al., 2024). Antibody staining is a demanding test of reproducibility, because the same reagents are used across many techniques, from western blotting and flow cytometry to the staining of cells and tissue sections, each with its own protocol. The controls an antibody needs, and the conditions that must be reported, depend on the technique: an antibody that works on a western blot may fail on a fixed tissue section (Uhlen et al., 2016; Kahn et al., 2024). Repeating an antibody stain needs two kinds of information. The first is the *identity* of the antibody: preferably a persistent identifier such as a Research Resource Identifier (RRID), or at least its supplier and catalogue number, with the clone for a monoclonal antibody. Vasilevsky et al. (2013) found that 54% of research resources could not be uniquely identified from the papers that used them, prompting the introduction of RRIDs to solve this problem (Bandrowski et al., 2016). The second is the *protocol*: fixation, antigen retrieval, permeabilisation, blocking, the dilution, time and temperature of each incubation, the washes and the detection. Not every step applies to every stain: antigen retrieval concerns fixed tissue, for example, and permeabilisation intracellular targets, so what a complete protocol must state depends on the technique and the sample (Methods).

Reporting standards ask mainly for the first. For commercial antibodies the MDAR framework asks for the supplier, catalogue number and RRID where available (Macleod et al., 2021), and the Key Resources Table of the Cell Press STAR Methods format, which eLife has also encouraged since 2017 (eLife, accessed 22 September 2026), lists every reagent with its source and identifier. Both MDAR and STAR record *what* was used rather than *how*. Broader checklists address study design rather than protocol: the Landis consensus asks for randomisation, blinding, sample-size estimation and data handling (Landis et al., 2012), and the ARRIVE guidelines cover the design and conduct of animal studies. Even these guidelines change what is actually published only modestly. After the Nature journals introduced a reporting checklist, the share of *in vivo* studies reporting all four Landis items rose from 0% to 16.4% (NPQIP Collaborative Group, 2019), and a randomised trial of an ARRIVE checklist at PLOS ONE did not produce a single fully compliant manuscript (Hair et al., 2019). Today, no reporting standard asks how an antibody stain was done, step by step.

Audits of the published literature find incomplete reporting wherever they look. Full protocols were provided in one of 441 biomedical articles published between 2000 and 2014 (Iqbal et al., 2016) and in one of 104 published between 2015 and 2017 (Wallach et al., 2018), and an automated assessment of rigour criteria found that fewer than half were routinely addressed (Menke et al., 2020). These audits asked whether a protocol was shared at all, or whether rigour criteria were met, not which conditions a methods section actually states. Audits of antibodies have mostly asked whether the reagent can be identified. Closest to the present study, Kroon et al. (2022) examined 551 articles with western blots and found that methods sections often omitted the blocking step and the antibody labelling protocol. While informative, this study is limited because it covered one technique and measured only one aspect of complete reporting. The present study aims to expand on past research by scoring the conditions of the antibody staining step by step across techniques, fields and journals.

Here, we audited 1,200 open-access papers published from 2021 to 2025 in cancer biology, immunology and neuroscience, drawn as stratified random samples of 400 per field within 60 general and field-specific journals chosen by the authors for their relevance and scientific prestige (Methods). For five techniques, i.e., western blotting, immunohistochemistry, immunofluorescence, immunocytochemistry and flow cytometry, we scored the eight protocol steps and section thickness separately, distinguishing a step that is only named from one whose conditions are specified, and kept the identification of each antibody separate from the description of how it was used. We asked how completely papers report both, whether fields and techniques differ, whether journal requirements are associated with reporting completeness, and where the variation lies: between steps, protocols, papers and/or journals. Every value was extracted by a language model under a frozen codebook and tied to the sentence of the paper it came from; the reading was validated against blind human coding, and the two models used were compared on a bridge sample (Section 11; Methods). The audit matters beyond replication at the bench. Language models that are now used to plan experiments are trained on this literature and may carry its biases forward (Binz et al., 2025), and models trained on model-generated text lose the less common parts of the original data (Shumailov et al., 2024); an audit of methods reporting measures what such a model would have to guess.

## Methods

### Design and sampling frame

This is a cross-sectional audit of open-access research papers in cancer biology, immunology and neuroscience published 2021–2025. For each field we defined a sampling frame of open-access papers in a fixed set of journals, retrieved by a field-specific search (Supplementary Methods, verbatim, with run dates, seeds and checksums). The frame was divided into journal groups (core field journals, clinical, specialist, *Frontiers* and general journals filtered by subject term; the groups differ between fields) and two publication periods (2021–2023 and 2024–2025), giving 28 strata: 6 in cancer, 10 in immunology and 12 in neuroscience. The two periods are also compared descriptively. This comparison was added after review of the main analysis and specified on 18 December 2026, before any period figure was computed; it uses the same four estimators as the printed figures and the same bootstrap procedure, with each change taken inside the replicate so that one interval covers it. Odds ratios adjusted for field are reported in Table S17 but are not used as tests. Within each stratum, papers were drawn at random to fixed quotas. Allocation was not proportional to frame size, so that no single high-volume journal dominated a field, and each paper carries the weight of its stratum’s share of the frame. The cancer frame was searched in PubMed Central and the immunology and neuroscience frames in PubMed; these and other differences between the three fields’ frames are listed in the Supplementary Methods.

Each paper was assigned a single preparation stratum by a precedence rule in which a tissue preparation takes priority over a suspension preparation; 463 of 1,200 papers (38.6%) used applications spanning both, so for those papers the second stratum is set aside. The stratum is recorded for description and sampling control only: no reported estimate, interval or model term is computed within or adjusted for it, and the resampling strata are journal tier by year band within field.

### Journal selection

The journals were chosen by the authors before any paper was drawn: each field’s list was fixed before that field’s frame was searched, in September 2026. For each field we compiled a list of leading journals, general and field-specific. A first set of candidates came from Google’s AI Mode in search. The lists were then extended and checked in a conversation with an AI assistant (Claude Sonnet 5, Anthropic), which was asked for the leading general and topic-specific journals in each field. The authors reviewed the candidates, grouped the journals into strata (core field journals, clinical, specialist, Frontiers, and general journals filtered by subject term), and fixed the lists before sampling. The choice of journals is therefore purposive, not a formal ranking, and no written inclusion criterion was applied. Papers were drawn at random within the chosen journals, so the findings describe the 60 journals that contributed papers (cancer 18, immunology 23, neuroscience 29), listed with their sample sizes and weights in Table S1; frame sizes are given by stratum in the Supplementary Methods.

### Qualifying papers

Sampling had two stages. First, a random draw from each field’s frame was screened in full: 500 cancer, 500 immunology and 930 neuroscience papers, from frames of 11,976, 36,523 and 38,913 open-access articles. A paper qualified if it used antibody staining in at least one of western blotting, immunohistochemistry, immunofluorescence, immunocytochemistry or flow cytometry; 374 cancer, 351 immunology and 400 neuroscience papers did. This draw is the denominator for the prevalence figures in Results 1. Second, where the screened draw gave fewer than 400 qualifying papers, further papers were drawn from the same strata and read in draw order until the 400th qualified, each taking its stratum’s weight; this added 26 cancer and 49 immunology papers. The corpus is therefore 400 qualifying papers per field, 1,200 in all. Across both stages 1,358 papers were read in full, of which 158 were found not to stain (2 cancer, 18 immunology, 138 neuroscience) and were excluded.

Non-research items were removed at the search, by publication type in immunology and neuroscience and by a title rule in cancer (corrections, errata, retraction notices, comments, replies and similar); any that remained, including reviews, were removed at screening. Retracted papers were excluded at the search in all three fields, by title in cancer and by publication type in immunology and neuroscience. A paper qualified only if its own Methods described an antibody used for western blotting, immunohistochemistry, immunofluorescence, immunocytochemistry or flow cytometry; a figure legend alone did not count. Papers that named their antibodies only in figure legends, with no details, were therefore excluded, so the estimates, if anything, overstate how completely papers report. Papers whose antibodies were only therapeutic, only a bead reagent for pull-down or chromatin immunoprecipitation, or only described in a cited protocol did not qualify, nor did staining taken from a diagnostic pathology report or neuropathology performed by a brain-bank core. In cancer, papers that PubMed indexed with no neoplasm heading were reviewed for field relevance by R.B., and one was excluded and replaced from the top-up draw; in immunology and neuroscience the field was defined by the sampling frame (the field’s journals, plus field MeSH terms for general journals). Because the three fields’ searches handled article type differently, the differences are listed in the Supplementary Methods.

One paper (PMC7943808), the practice paper used to develop the reading, was kept out of the 202-paper re-reading by design and remains in the estimates on its original prompt version 10 reading, with its supplementary material unread. Excluding it moves cancer identification from 50.8% to 50.7%; scoring it as identifying none of its primaries moves it to 50.5%.

### Reading and scoring

Each paper’s methods, figure legends and supplementary methods were read by a large language model (Anthropic Claude; models and prompt versions below) that recorded every antibody (role, target, supplier, catalogue number, clone, RRID, conjugate, dilution) and every staining protocol, step by step, with the text supporting each entry. These readings (snapshot of 26 September 2026, fingerprinted) were scored by one versioned scoring code for all 1,200 papers, so the main results rest on one reading and one scoring. The scoring code applies the authors’ coding rulings; among them, reagents that are not antibodies (dyes, tetramers, streptavidin and similar) are excluded from the primary antibodies. A step written as “as described above” is credited with the steps of the protocol it refers to, of the same technique in the same paper; counting only each protocol’s own text is reported as a sensitivity analysis.

Readings were produced between 15 and 26 September 2026 by two models, claude-opus-5 and claude-opus-5-5, under 11 prompt versions. Of the 1,200 papers analysed, 689 are attributed to claude-opus-5 by a recorded field and 401 to claude-opus-5-5; a further 110 carry no model or run date and are attributed to claude-opus-5 by the authors’ own run record rather than by any field in the extraction, giving 799 and 401. The first author states that those 110 were read on 18 September under prompt version 10; the records themselves were not edited. The model is therefore largely confounded with field, since all 400 neuroscience papers were read by claude-opus-5-5 and all but one of the 800 cancer and immunology papers by claude-opus-5; the bridge comparison (see *Validation of the reading* below) measures the effect of the instrument.

The headline figures use the September snapshot reading for every paper. A later re-reading of 202 papers measures the accuracy of that reading and does not replace or adjust it (Re-reading, below).

In 115 of the 1,200 papers (9.6%; 32 cancer, 52 immunology, 31 neuroscience) the reading cites supplementary material that it did not take in, so for those papers the coverage figures are a floor rather than an estimate. Excluding them raises identification of every primary from 41.2% to 41.5% and full reproducibility under the essential-steps rule from 7.9% to 8.1%; complete protocols move in each field (cancer 3.5 to 3.5, immunology 9.2 to 9.3, neuroscience 27.4 to 27.3), and the balanced figure is unchanged at 13.4 only because the field changes offset.

RRIDs printed in a malformed form, such as a digit transposed or the registry prefix omitted, were sought across the stored reading sentences. 10 were found, in 7 papers; of these, 8 appear nowhere in the corresponding record, the reading having dropped rather than repaired them, and the remainder were repaired on secondary reagents only. No primary antibody in the corpus carries an identifier repaired from a malformed printed string, so the machine-resolvable figure is unchanged whether or not repaired identifiers are set aside. Because only sentences attached to a reagent are stored, this count is a floor, and identification is therefore slightly under-stated rather than over-stated.

#### Buffer rules (sensitivity analysis)

After the main scoring, two rules were defined for reagents named inside a buffer rather than as a step of their own. A permeabilising detergent stated as an ingredient of a buffer the specimen is incubated in counts as permeabilisation, even where the paper names no separate permeabilisation step; the detergents that count are Triton X-100, saponin, NP-40 and digitonin, and the buffers that count are the blocking buffer, the antibody diluent and the staining or permeabilisation buffer in flow cytometry. Tween 20 is not inferred as permeabilisation from any buffer; where a paper names a permeabilisation step performed with Tween, that step keeps its credit, the measure being whether a step is reported rather than whether the reagent is effective. Correspondingly, a protein blocker named in a flow-cytometry staining buffer counts as blocking, and counts as specified where its concentration is given. Applied to the corpus, the first rule changed 17 protocols in 13 papers and the second changed 72 flow-cytometry protocols; every change raised the recorded step level. Because these rules were defined after the main scoring, the primary figures use the scoring as fixed on 29 September, and the buffer rules are reported as a sensitivity analysis (Results, Section 10).

### Measures

#### Antibody identification

A primary antibody is identified when its record carries an RRID or, failing that, a supplier with a catalogue number; a clone alone does not identify a product. A paper identifies every primary when all its primary antibodies are identified; papers with no primary antibody are excluded from this measure.

Ten papers (2 cancer, 8 immunology) had no primary antibody in the scored data and are excluded from the identification and full-reproducibility measures.

#### Dilution

A dilution is counted when an amount is given in one of ten accepted forms; “used as recommended by the manufacturer” and similar phrases give no amount.

#### Protocol steps

For each protocol, each applicable step (fixation, antigen retrieval, section thickness, permeabilisation, blocking, primary incubation, secondary incubation, detection, washes; applicability depends on the technique) was scored as specified (its conditions given), mentioned without conditions, or not mentioned. Steps specified per protocol is the share of a protocol’s applicable steps that are specified, averaged over protocols.

#### Oligo-barcoded antibodies

A TotalSeq, CITE-seq or hashtag reagent is an antibody, but its detector is a sequencer. Such reagents are kept in the record and leave every scored denominator. The test is the readout rather than the conjugate: an oligo-conjugated antibody read by a microscope, as in CODEX or a proximity ligation assay, remains scored, while one on a flow cytometry application, or with no application assigned, is read by sequencing and is not.

#### Protocols with no antibody

A reagent panel may contain no antibody, for example a lectin, a nuclear counterstain and a labelled toxin. Such a protocol is recorded, because its reagents and conditions are data, but it enters no coverage slot, no antibody count and no completeness denominator. The test is applied per protocol, so a paper whose flow panel uses antibodies and whose imaging panel uses lectins does not have the imaging counted on the strength of the flow.

#### Patient autoantibodies

A patient’s or an animal’s autoantibody counts as a primary antibody when the serum, plasma or cerebrospinal fluid is applied to tissue, cells or a blot as the staining reagent, and does not count when the autoantibody is the analyte being measured, as by ELISA, line blot or a diagnostic panel. Where a specimen is both applied to the sample and measured as a quantity, its use as the staining reagent governs.

#### Complete protocols: the essential-steps rule

Defined on 29 September 2026, before the analysis. A protocol is complete when (i) every essential step is specified; (ii) every other applicable step is specified or not mentioned, so that a step named without its conditions fails but a step not mentioned at all does not count against completeness; and (iii) washes are at least mentioned. Essential steps: fixation, blocking, primary incubation and detection for immunohistochemistry, immunofluorescence and immunocytochemistry; blocking, primary incubation and detection for western blots; primary incubation for flow cytometry. Antigen retrieval is essential for immunohistochemistry, immunofluorescence and immunocytochemistry on formalin-fixed paraffin-embedded tissue, tissue microarrays or archival clinical samples.

Secondary incubation is essential when the paper records a secondary antibody for that technique, when any primary for that technique is unconjugated or biotinylated (for flow cytometry, biotinylated only), or when no primary is linked to that technique; enzyme, fluorochrome, metal and oligonucleotide conjugates are direct labels.

#### Complete protocols: the all-steps rule

A second rule, reported beside the first throughout: every applicable step except washes is specified, and a step not mentioned fails. Washes are excluded because every laboratory washes and their timing rarely decides whether a stain can be repeated. The two rules differ in kind, not only in strictness: western blots pass more often under the second rule because washes are not scored.

Under the essential-steps rule a non-essential step mentioned without its parameters does not count as reported, while the same step left unmentioned does. This is deliberate: a mention establishes that a step was performed under conditions the reader cannot reproduce, whereas silence about a non-essential step is consistent with its not having been performed. Permeabilisation is never treated as essential, so the asymmetry applies to all 2,804 permeabilisation steps in the corpus. The all-steps rule, which penalises silence as well, is reported alongside every affected figure. Under the buffer rules (sensitivity analysis), 2 permeabilisation protocols move from reported to not reported under the essential-steps rule, against 72 blocking protocols moved the other way.

#### Wash variants

Each rule is also computed with washes required to be specified and, for the essential-steps rule, with washes not scored.

#### Paper-level measures

A paper has all protocols complete when every one of its protocols is complete, and is fully reproducible when it identifies every primary and has all protocols complete.

Because the 10 papers without a primary antibody have no defined identification, they are excluded from the composite rather than counted as failures: the composite runs on 1,190 papers, while protocol completeness runs on all 1,200. The design degrees of freedom for the composite follow from that basis (1,190 clusters less 28 strata).

### Estimation

All estimates are weighted by the sampling weights. Because the design allocates 400 papers to each field while the fields’ frames differ greatly in size (immunology carries about half the population weight, 50.4%), “all fields” is the mean of the three field estimates, not a pooled corpus figure. Intervals are 95% percentile intervals from a stratified cluster bootstrap that resamples papers within the 28 strata (2,000 replicates, seed 20261204). Antibody measures are estimated per antibody, with per-paper means beside them; steps specified is estimated per protocol, and as a two-stage per-paper mean (protocol rates averaged within each paper, then across papers). A robustness figure shows every estimator (pooled steps, per protocol, per paper; inherited and own-evidence definitions); the order of the fields does not change across estimators.

### Comparisons and tests

Differences between fields were tested with design-based logistic regression (Wald test). Associations with a Key Resources Table or STAR Methods format (Key Resources Tables, STAR Methods sections and Lead Contact statements were each detected independently by keyword in the article XML, or in the extraction bundle text where no XML was held locally; a Key Resources Table was recorded whether or not the other two were present) and with journal policy were estimated by design-based models adjusted for field and technique (design-based logistic regression with a Taylor-linearised, with-replacement variance, in SPSS Complex Samples). The policy contrast compares journals that require the item with journals that state no requirement; journals that only encourage it are excluded from the contrast. The outcomes are identification of every primary (paper level), antibody identification and validation stated (antibody level), and the two identification measures, obtainable and machine-resolvable, on the antibodies used for the descriptive identification figures. Confidence intervals for the journal-policy odds ratios are the design-based intervals the statistical package reports, on 1,162 degrees of freedom. Journal policies (identification and validation requirements, antibody forms, checklists) were coded from each journal’s author instructions, with the source URL for every coded item and a verbatim quotation where one was captured (Supplementary Methods S-M3), for the 47 journals with papers whose instructions could be retrieved. The variance partition used multilevel logistic models with random intercepts for journal, paper and protocol (R, lme4; unweighted), with a cumulative-logit model (R, ordinal) for the three-level step outcome; the models were refitted on the final step file of 24,697 steps. The machine and the human coder were compared with exact McNemar tests on paired antibodies, per field; batch 1 rates carry exact (Clopper–Pearson) intervals.

### Validation of the reading

#### Blind comparison

Thirty papers were drawn for blind coding, and up to ten primary antibodies per paper were sampled at random from the model’s extraction, giving 240 antibodies. A co-author (R.B.) coded them from the papers without seeing any machine output. Each disagreement was adjudicated by A.B. against the paper, blind to which value came from which source (103 items), and the error rate of each source was computed per field (supplier, catalogue number, clone, RRID, dilution stated, missing row) on 207 paired antibodies; 16 items where the two sides had recorded different antibodies of the same target, or where target names overlapped (CD4 and CD44), were set aside as pairing artefacts, not scored as value errors.

#### Blind comparison of protocol steps

R.B. also coded each protocol’s steps in the thirty papers without seeing any machine output. Where his coding and the machine’s disagreed on a step, A.B. adjudicated against the paper, blind to which side gave which value. Where the two disagreed on permeabilisation, the dominant cause was not a missed reagent but protocol assignment: in each of the four adjudicated permeabilisation disagreements, another protocol of the same paper carried the permeabilisation step as fully specified while the protocol under comparison carried none. The human coder read the paper as a whole; the machine filed each sentence under one protocol. No rule for inheriting a step across protocols of one paper is applied.

#### Verification of pre-filled records (batch 1)

For 36 papers, A.B. verified the model’s records in a form that showed them pre-filled. Without the verifier’s knowledge, 26 antibody-table values were altered and 22 were blanked; 12 further items planted in protocol steps were not scored. The detection rates measure how far a human check of pre-filled output can be relied on, not the accuracy of the model.

#### Re-check of recorded dilutions

Antibodies for which the reading recorded no dilution were presented to a reviewer for checking, one review item per antibody, in two sets. Into each set, ten items for which the reading had recorded a dilution were interleaved at random and re-checked; the reviewer was not told which items were re-checks. They contained no planted errors, so the resulting bound applies to detected error only.

#### Re-reading

A subset of 202 papers was read a second time with a later prompt version (Results 12). Every printed estimate in this paper uses the first reading: the re-read measures the first reading’s accuracy rather than correcting it, and no printed figure is adjusted. The second reading judged 3 of the 185 compared papers not to use antibody staining; those three remain in the corpus and in every estimate.

#### Check of the buffer rules

The application of the two buffer rules was checked by hand against the papers. 20 protocols were drawn at random, with a fixed seed, from those the rules changed, and the rule had been applied correctly in all 20 (exact 95% lower bound 83.2%); taken separately, the permeabilisation rule was correct in 8 of 8 (lower bound 63.1%) and the blocking rule in 12 of 12 (lower bound 73.5%).

#### Bridge comparison of the two reading instruments

Because neuroscience and the other two fields were read by different models under different prompt versions, a bridge sample of 80 papers (40 neuroscience, 20 cancer, 20 immunology) was read twice from the same input file, once by each instrument (claude-opus-5 under prompt version 15, and claude-opus-5-5 under prompt version 16). Four readings by the second instrument were stopped by the provider’s safety filter, leaving 76 pairs. The model identity recorded for each bridge reading is the model’s own self-report, not an independent attestation. Where the two instruments listed different primary antibodies, A.B. ruled each disputed entry against the paper, blind to which instrument had listed it by row, although the overall direction of the difference was known before ruling.

An equivalence margin of 5 percentage points was chosen by the first author before the bridge readings were scored, but was recorded only after the result was known. The reading by which a difference counts as one-directional, namely that it must be significant, was likewise settled after the result was known. The verdict does not depend on the margin’s value. The difference on the continuous outcome was -0.07 percentage points, with a 95% interval from -2.34 to +2.12, so any margin at or above 2.34 percentage points yields the same verdict, which is less than half the margin stated (2.34 against 5). The pre-specification claim rests on the first author’s record; the conclusion does not. After the rulings, no binary outcome differed significantly between the instruments.

The two instruments did not fail symmetrically. Of the primary antibodies each omitted, the first instrument (claude-opus-5) omitted 16 and the second 7. All seven of the second instrument’s omissions were antibodies that carried an identifier and a stated dilution. Nine of the first instrument’s sixteen carried neither a vendor nor a catalogue number, and six carried no dilution. Because an omitted unidentified primary cannot count against its paper, the first instrument’s omissions tend to raise the proportion of papers recorded as identifying every primary and as stating every dilution, while the second instrument’s cannot move either. The asymmetry therefore runs in the direction that flatters the fields the first instrument read, cancer and immunology (Limitations).

### Computation and verification

Every estimate in this paper was computed by script from frozen inputs, in Python 3.10.12 (numpy 2.2.6, scipy 1.15.3, pandas 2.3.3, statsmodels 0.15.0), and in R 4.3.3 (lme4 1.1.35.1, ordinal 2023.12.4) for the variance partition; design-based estimates and tests were also computed in IBM SPSS Statistics 31. The corpus, the extraction records and the analysis code are fingerprinted by SHA-256 manifests, and every resampling procedure uses a fixed, recorded seed. A large language model wrote the analysis code and drafted the text under the authors’ direction. No number in the manuscript, its tables or its supplement was entered, derived or rounded by hand; each is listed in a register naming its source file, selection and transformation. A checking script confirms that every printed value re-formats from its stored value and that every named source file exists. The accuracy figures for G-CAP (Discussion) are reported from that tool’s own release instead.

A second implementation, written independently from the written rules without access to the first implementation’s code, reproduced the completeness classification exactly: every protocol verdict and every essential-step flag agreed. The first comparison found a difference in how one step’s essential flag was assigned; it was traced, the rule was stated precisely, and both implementations were rerun before agreement was reached.

The headline estimates were then recomputed independently by a co-author (R.B.) in IBM SPSS Statistics 31 Complex Samples, from the same data files and the same sampling design (28 strata, papers as clusters, sampling weights), using a different program and Taylor-linearised intervals. Estimates were extracted from the SPSS output by script, independently of the code that produced our figures; of the 44 estimates read from the SPSS export, the 28 that correspond to a per-field or per-technique figure of ours agreed exactly, to the precision SPSS displays, and the batch 1 counts reproduced exactly. The remaining 16 are of two kinds: 10 are pooled estimates, which SPSS computes as a population-weighted total where our files report the balanced mean of the three fields, and 6 are per-field cells of two quantities our files do not carry. Table S14 lists all 28 compared values, together with the 6 pooled estimates that have a counterpart in our files; the other 4 pooled estimates have none. The journal-policy models (Section 8) were re-run in SPSS 31 in the same way and agreed with the scripts to the fifth decimal on every coefficient. Intervals reported in this paper are from the stratified cluster bootstrap; Taylor intervals differ slightly, most near zero and where the design effect is largest. The SPSS check also found two defects in our data files, a non-unique protocol identifier and unescaped commas in free-text fields, which were corrected before the final run.

Supplementary text was re-extracted from the open-access package in November 2026 for later validation exercises. That extraction is retained in fingerprinted archives that verify against their recorded hashes, together with the scripts that made it. No figure reported here depends on it: the readings behind every reported figure were produced in September 2026, before the extraction was made.

### Use of artificial intelligence

Large language models were used at six stages of this study. At each stage the authors set the rules and made the decisions, and the model’s output was checked by a method that did not rely on the model itself. Table 1 lists what the model did, what the authors did, and how the output was checked.

**Table 1.** Use of artificial intelligence at each stage of the study.

| **Stage** | **What the model did** | **What the authors did** | **How it was checked** |
|---|---|---|---|
| Journal lists | Google AI Mode and Claude Sonnet 5 suggested candidate journals for each field | Selected the journals, grouped them into strata and fixed the lists before sampling | The choice is reported as purposive; every journal is listed with its weight (Table S1) |
| Reading the papers | Recorded every antibody and every staining protocol, step by step, each entry with the verbatim sentence that supports it | Wrote the codebook and the coding rulings, froze them before scoring, and adjudicated every disagreement | Blind comparison with a human coder on 30 papers; verification of pre-filled records with planted errors; re-reading of 202 papers (Validation of the reading) |
| Scoring | Wrote the scoring code from the written completeness rules | Wrote and fixed the rules | A second implementation, written from the rules alone, reproduced every verdict (Computation and verification) |
| Statistical analysis | Wrote the analysis scripts | Specified the analyses and the estimands before the final run | Every number computed by script from fingerprinted inputs; headline estimates recomputed independently by R.B. in SPSS |
| Drafting and coordination | Drafted text, analysis plans and proposed decisions, in separate working sessions | Made every decision, recorded in numbered decision files, and revised all text | Each decision traceable to a dated file; numbers in the text taken only from generated output |
| Literature | Assisted literature searches | Selected the sources | Every reference verified by the authors against PubMed or the publisher’s record; none cited from a model’s memory |

The models were not used to set coding rules, to adjudicate between the machine and the human coder, or to compute, derive or round any number reported in the text. Most numbers found to be wrong during the work came from scripts given the wrong input or estimator rather than from models writing numbers in prose; they were caught because every printed figure is recomputed by code and checked against the number register, and each superseded value is kept with the reason it was withdrawn. This is why the analysis was organised so that models write code and people and a second program check the results. The open checker released with this paper (G-CAP) applies the same extraction and completeness rules to a single manuscript (Discussion). The authors take full responsibility for the content; no AI tool is an author. The models, versions, dates of use and prompt versions are listed in the Supplementary Methods, and the prompts and codebook are deposited with the code.

## Results

### 1. The corpus

The 1,200 papers, 400 per field from 60 journals (design in Methods), hold 3,649 staining protocols and 20,004 primary antibodies (Table 2). Antibody staining was common in the drawn papers: 74.8% of cancer papers used it, 68.9% of immunology papers and 40.7% of neuroscience papers (weighted estimates among the papers screened in full; see Methods).

**Table 2.** The corpus, by field.

|  | Cancer | Immunology | Neuroscience | All |
|---|---|---|---|---|
| Papers | 400 | 400 | 400 | 1,200 |
| Papers with ≥1 primary antibody | 398 | 392 | 400 | 1,190 |
| Protocols | 1,395 | 1,249 | 1,005 | 3,649 |
| Primary antibodies | 7,989 | 7,505 | 4,510 | 20,004 |
| Primaries per paper (weighted mean) | 20.0 | 15.3 | 10.6 | 15.3 |
| Flow cytometry, share of protocols (weighted) | 29.0% | 54.9% | 9.0% | 31.0% |

The fields use different techniques: flow cytometry makes up over half of immunology’s protocols but under a tenth of neuroscience’s (Table 2). Section 6 compares the fields at a common technique mix.

### 2. Completeness of reporting

Only 7.9% of papers report their antibody staining well enough to repeat it from the text: every primary antibody identified and every protocol complete (Table 3; Figure 1). In cancer the figure is 2.5%. A protocol gives conditions for half of its applicable steps (50.5%), and two thirds of primary antibodies are identified (69.1%).

**Figure 1.**
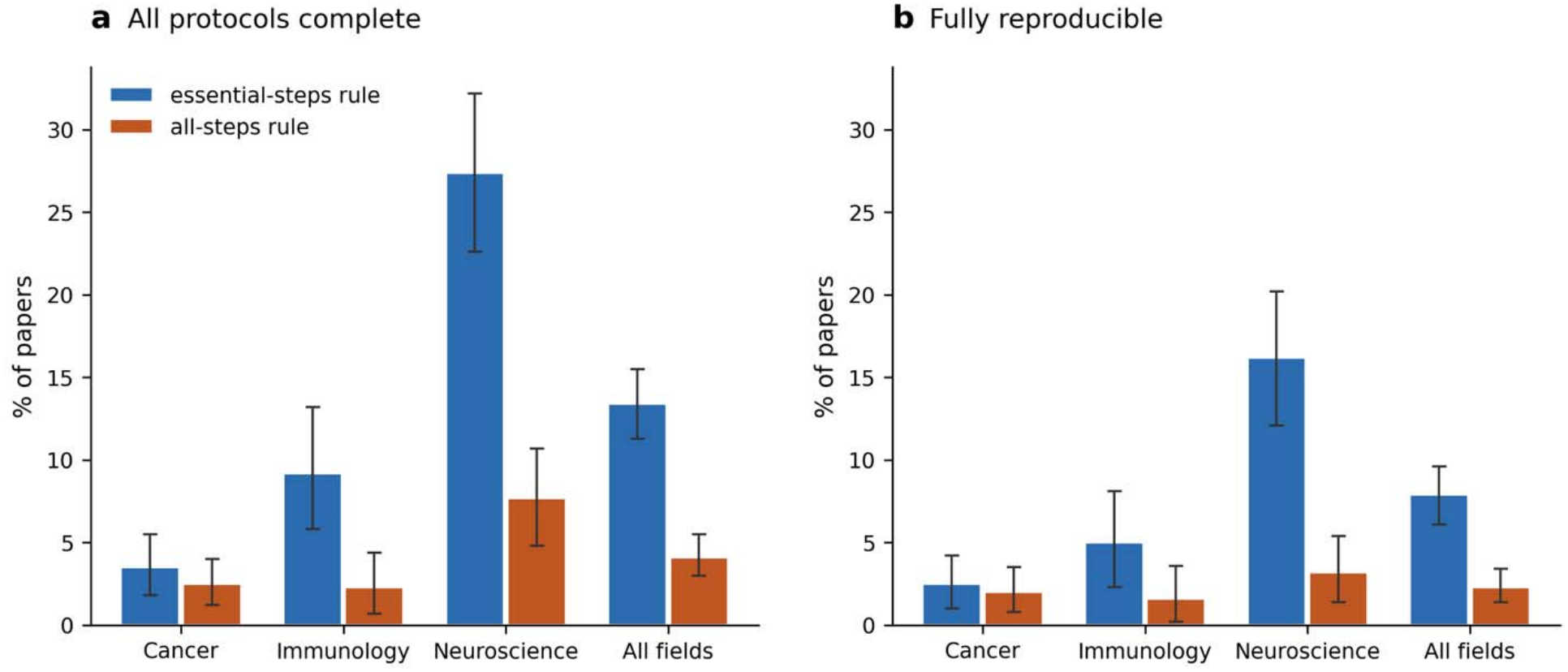
Paper-level completeness under the two completeness rules. **a**, *all protocols complete*: every antibody-staining protocol in the paper is complete. **b**, *fully reproducible*: every protocol is complete **and** every primary antibody is identified, so the paper could be repeated from its own text. A protocol is complete when each step the technique requires is specified; the essential-steps rule does not count an unmentioned step against a protocol, the all-steps rule does. Bars are weighted estimates by field and for the three fields balanced; whiskers are 95% stratified cluster bootstrap intervals, 2,000 replicates, seed 20261204. Unit: the paper; n = 1,190 papers with at least one primary antibody. The difference between fields under the essential-steps rule is significant on a design-based test: Wald F(2, 1161) = 19.14, p < .001.

**Table 3.** Completeness of reporting, by field: weighted percentages with 95% bootstrap intervals.

|  | **Steps (per protocol)** |  | **Antibody identified** |  | **Dilution stated** |  | **Papers** |  |  |
|  | specified | described | per antibody | per paper | per antibody | per paper | All primaries identified | All protocols complete | fully reproducible |
|---|---|---|---|---|---|---|---|---|---|
| **All fields** | 61.9 [60.5–63.3] | 50.5 [49.0–52.0] | 69.1 [65.8–72.1] | 65.7 [63.0–68.4] | 52.3 [49.0–55.8] | 55.2 [52.5–57.8] | 41.2 [38.1–44.4] | 13.4 [11.3–15.5] | 7.9 [6.1–9.6] |
| **Cancer** | 59.2 [56.9–61.3] | 47.5 [45.1–49.9] | 82.8 [79.1–86.3] | 78.3 [75.0–81.6] | 55.0 [49.9–60.4] | 52.9 [48.9–57.1] | 50.8 [45.8–55.6] | 3.5 [1.8–5.5] | 2.5 [1.0–4.2] |
| **Immun.** | 54.7 [52.0–57.4] | 40.7 [37.9–43.6] | 53.8 [47.0–60.5] | 49.0 [43.2–54.8] | 32.4 [25.6–39.2] | 36.1 [30.5–41.8] | 30.0 [24.2–36.1] | 9.2 [5.8–13.2] | 5.0 [2.3–8.1] |
| **Neuro.** | 71.9 [69.6–74.3] | 63.3 [60.9–65.8] | 70.7 [65.0–76.1] | 69.8 [65.6–73.8] | 69.5 [64.3–74.8] | 76.5 [72.4–80.5] | 42.8 [37.4–48.5] | 27.4 [22.6–32.2] | 16.2 [12.1–20.2] |

Identifying an antibody and reporting how it was used are separate habits (Table 3). Cancer identifies antibodies best and completes protocols worst: 82.8% of its primaries are identified, but only 3.5% of its papers report every protocol completely. Neuroscience completes protocols best (27.4% of papers).

Identification is also reported as two separate measures (Methods; Table S2, panel B). Among primary antibodies other than the 179 made in-house, 69.0% (95% CI 65.6 to 72.2) carry a supplier and catalogue number, so that a reader could obtain them, and 13.3% (10.8 to 16.0) carry a well-formed RRID that software can resolve. At the paper level, 42.1% (38.9 to 45.2) of papers make every primary obtainable and 3.6% (2.5 to 4.9) make every primary machine-resolvable (cancer 53.1% and 3.0%, immunology 30.5% and 2.0%, neuroscience 42.5% and 5.9%). The RRID rarely fills a gap the catalogue number leaves: of 19,825 primaries, 2,578 carry both, 11,216 only a catalogue number, 167 only an RRID and 5,864 neither.

The wash range shows how the fully reproducible share moves when washes must be specified (lower figure) or are not scored (upper figure).

Percentages, weighted, with 95% intervals from the stratified cluster bootstrap (2,000 replicates, seed 20261204). The wash range for fully reproducible papers is 6.4–9.8% across all fields and 1.3–4.5% in cancer.

### 3. How the failures are distributed across papers

Identification is all-or-nothing by paper, while step reporting is partial in nearly every paper (Figure 2). Of papers with antibodies, 41.2% identify every one and 22.6% identify none. Only 2.3% of papers specify every step, and 7.4% specify none.

**Figure 2.**
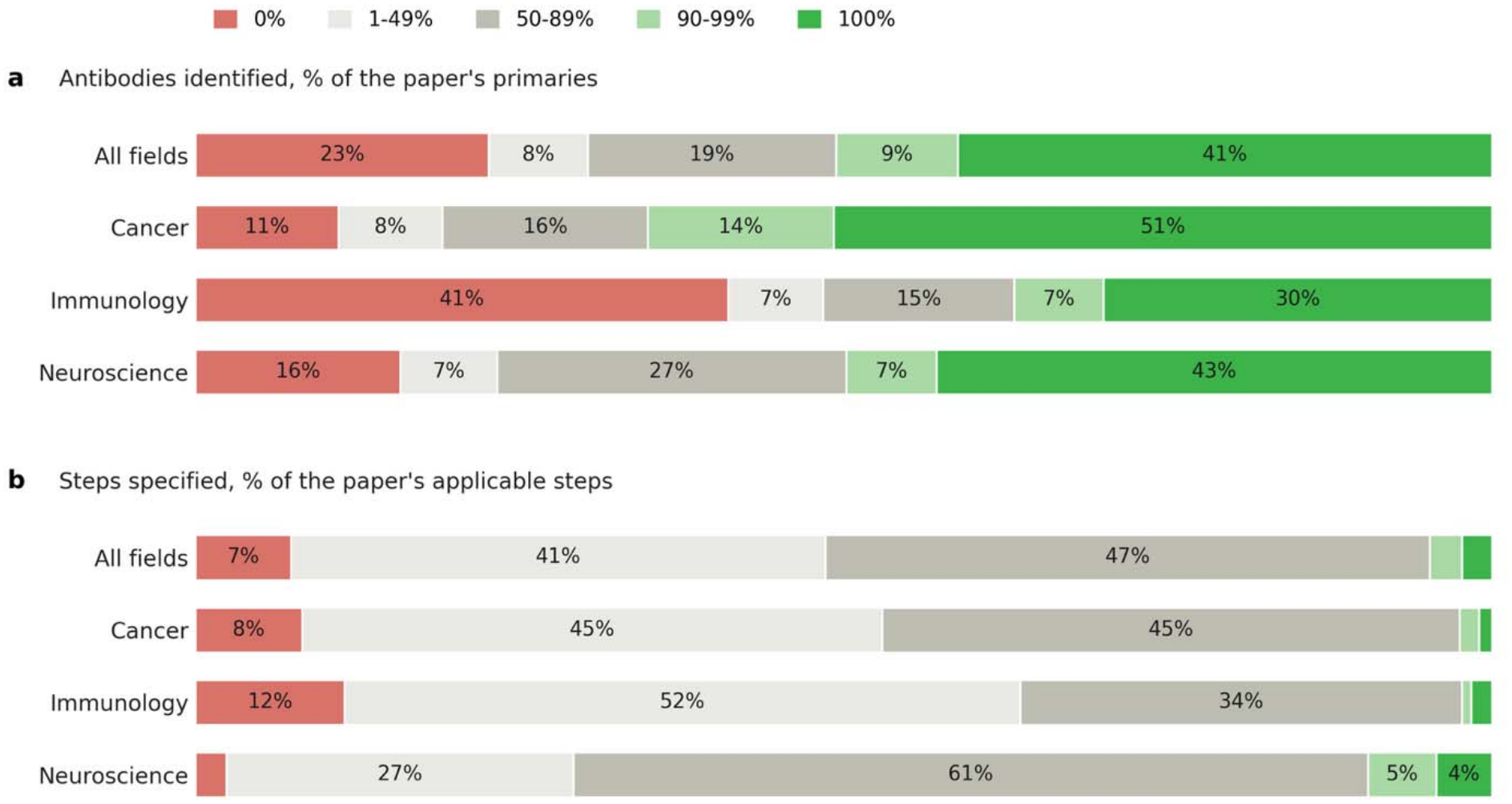
Identification is all-or-nothing by paper, while step reporting is partial. Each bar is the whole of a field’s papers, divided by how much of one thing the paper reports. **a**, the share of the paper’s primary antibodies that are identified. **b**, the share of the paper’s applicable protocol steps that are specified. The five bands are 0%, 1-49%, 50-89%, 90-99% and 100%, so the leftmost band is papers that report none and the rightmost is papers that report all. Identification is bimodal, with papers massed at 0% and at 100%; step reporting is not, with most papers in the middle bands. Segments below 4% are drawn without a label. Weighted; unit: the paper; n = 1,190 papers with antibodies in **a** and 1,200 with protocols in **b**.

The mean hides both patterns. Immunology is the extreme case for identification: 41.1% of its papers identify none of their antibodies, and the median immunology paper identifies 57.9%. For steps, the middle of the distribution holds almost every paper in every field (Figure 2). A paper either has an identification habit or it does not, but no field has a habit of complete protocols.

### 4. Identification exceeds description

In every field, papers identify their antibodies more completely than they describe how they used them (Table 3). At the paper level the gap is wide everywhere: the share of papers identifying every primary antibody is 50.8% in cancer, 30.0% in immunology and 42.8% in neuroscience, against 3.5%, 9.2% and 27.4% that report every protocol completely, with intervals that do not overlap in any field. Per unit the pattern is the same in cancer (82.8% of primaries identified, 47.5% of applicable steps specified) and immunology (53.8% and 40.7%), but in neuroscience the two are close (70.7% and 63.3%) and their intervals overlap. Cancer shows the gap most sharply: it identifies antibodies best of the three fields and completes protocols worst (Table 3).

Within papers the two rarely go together (Table S2, panel C). Among the 1,190 papers with at least one primary antibody, 7.9% (95% CI 6.2 to 9.7) both identify every primary and report every protocol completely, and 33.3% (30.3 to 36.2) identify every primary but leave at least one protocol incomplete. So of the papers that identify every primary, 80.2% (75.7 to 84.4) still leave a protocol incomplete.

### 5. Fields and publication periods

The fields differ on two separate dimensions (Table 3). Cancer identifies antibodies best: 82.8% of primary antibodies are identified, against 53.8% in immunology and 70.7% in neuroscience. Neuroscience describes protocols best: a protocol specifies 63.3% of its applicable steps, against 47.5% in cancer and 40.7% in immunology. The share of fully reproducible papers differs between fields under the essential-steps rule (design-based logistic regression, Wald F(2, 1161) = 19.14, p < .001; computed in SPSS by R.B.), with neuroscience highest (16.2%) and cancer lowest (2.5%). That ordering is not robust to the completeness rule: under the all-steps rule the three fields are close and cancer moves above immunology (Figure 1).

#### Publication period

Comparing the 708 papers published in 2021–2023 with the 492 published in 2024–2025, antibody identification improved while protocol reporting changed little (Table S17). The share of primary antibodies identified rose by 10.0 percentage points (95% interval 3.3 to 16.1). The share of applicable steps specified per protocol rose by 3.2 points (0.2 to 6.4); the interval nearly reaches zero and the field-adjusted model does not reach significance, so this is at most a small rise. No change was detected in the share of primary antibodies with a resolvable RRID (2.9 points, −2.5 to 8.3) or in the share of fully reproducible papers (0.9 points, −2.6 to 4.4). Full reproducibility requires every component at once, so it is limited by the least-reported one, and identification is not that component; this is our interpretation of the four comparisons, not a separate finding.

### 6. Technique

Under the essential-steps rule, complete protocols range from 20.8% of western blots and 23.3% of immunohistochemistry protocols to 35.7% of immunofluorescence and 45.3% of immunocytochemistry protocols, with flow cytometry at 26.6% (Figure 3). Requiring every applicable step to be specified reverses part of that order. Western blots rise to 30.1%, because the second rule does not score washes, which 66.7% of western blot protocols never mention. Flow cytometry falls to 3.2% and immunohistochemistry to 3.4%. The reason is visible in how complete protocols reach that status: 89.9% of complete flow cytometry protocols and 86.3% of complete immunohistochemistry protocols pass at least one step only because it is not mentioned, against 0.0% of complete western blots. In immunohistochemistry, antigen retrieval was exempt for 136 of 780 protocols only because the sample preparation was not stated (Table S5).

**Figure 3.**
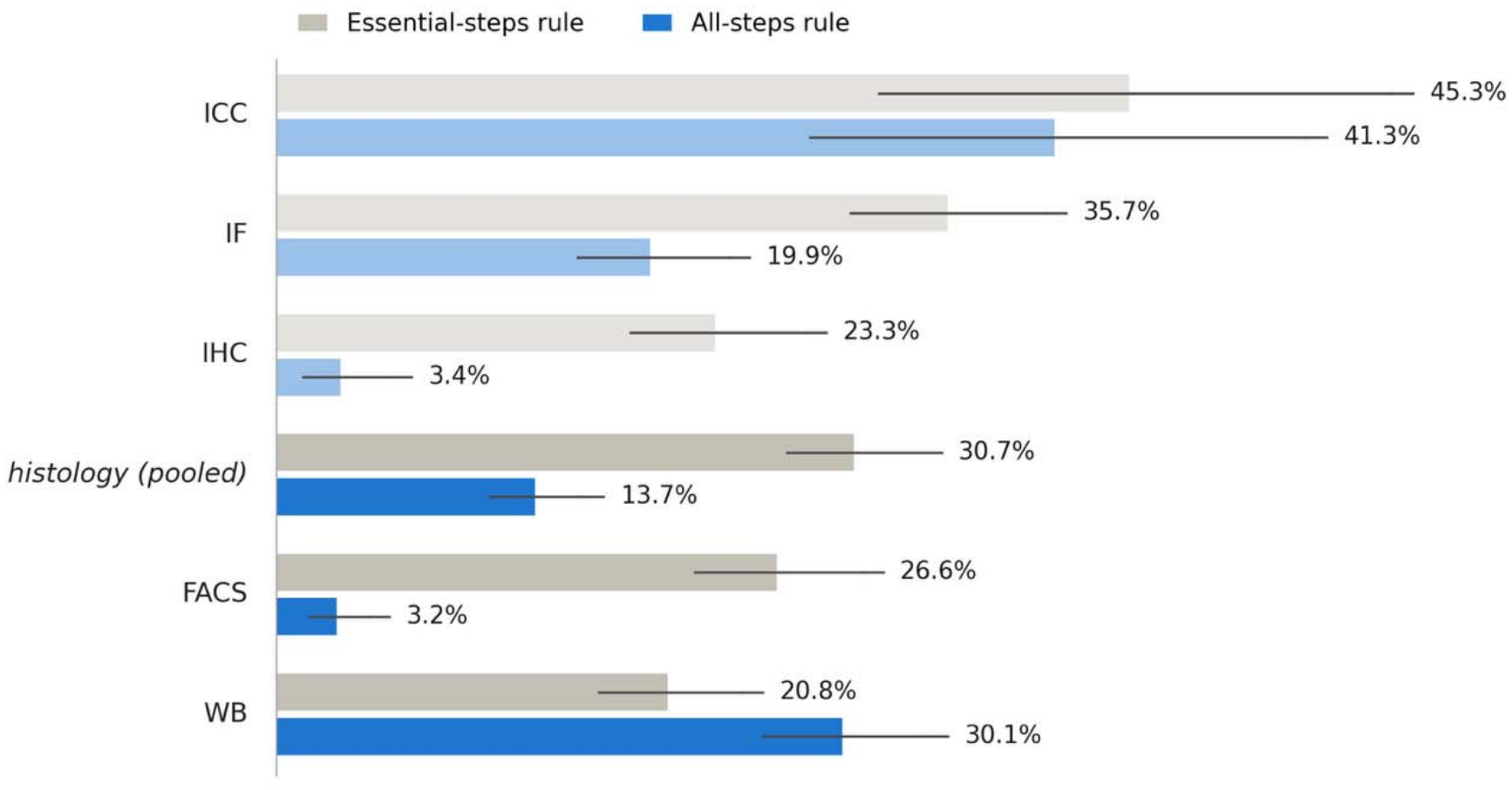
Protocol completeness by technique, under both rules. Weighted share of protocols that are complete, by technique, under the essential-steps rule and under the all-steps rule; lines are 95% stratified cluster bootstrap intervals, 2,000 replicates, seed 20261204. The three techniques that make up histology, IHC, IF and ICC, are shaded and drawn paler, and are shown separately rather than pooled; histology = IHC + IF + ICC. Western blot is the one technique that rises under the all-steps rule, because that rule does not score washes while the essential-steps rule requires washes to be at least mentioned, and 66.7% of western-blot protocols never mention them. Unit: the protocol.

### 7. Steps form a graded order

Within each technique the steps fall into a graded order (Figure 4; Table S4). The step most often specified is detection in western blot (70.9%); fixation in immunohistochemistry (72.7%); detection in immunofluorescence (90.1%); detection in immunocytochemistry (88.0%); primary incubation in flow cytometry (53.0%). The step least often specified is washes in western blot (25.9%); permeabilization in immunohistochemistry (30.4%); retrieval in immunofluorescence (29.1%); washes in immunocytochemistry (50.9%); secondary incubation in flow cytometry (10.0%). Most of the gap is silence rather than vague mention: permeabilisation, for example, is not mentioned at all in 69.5% of immunohistochemistry protocols. The exception is the incubations: in every technique the step most often named without its conditions is the primary or the secondary incubation. The primary incubation is named without parameters in 36.8% of flow cytometry protocols, 27.4% of western blots and 23.1% of immunohistochemistry protocols. A reader can usually tell that an antibody was applied, but not at what dilution, for how long or at what temperature.

**Figure 4.**
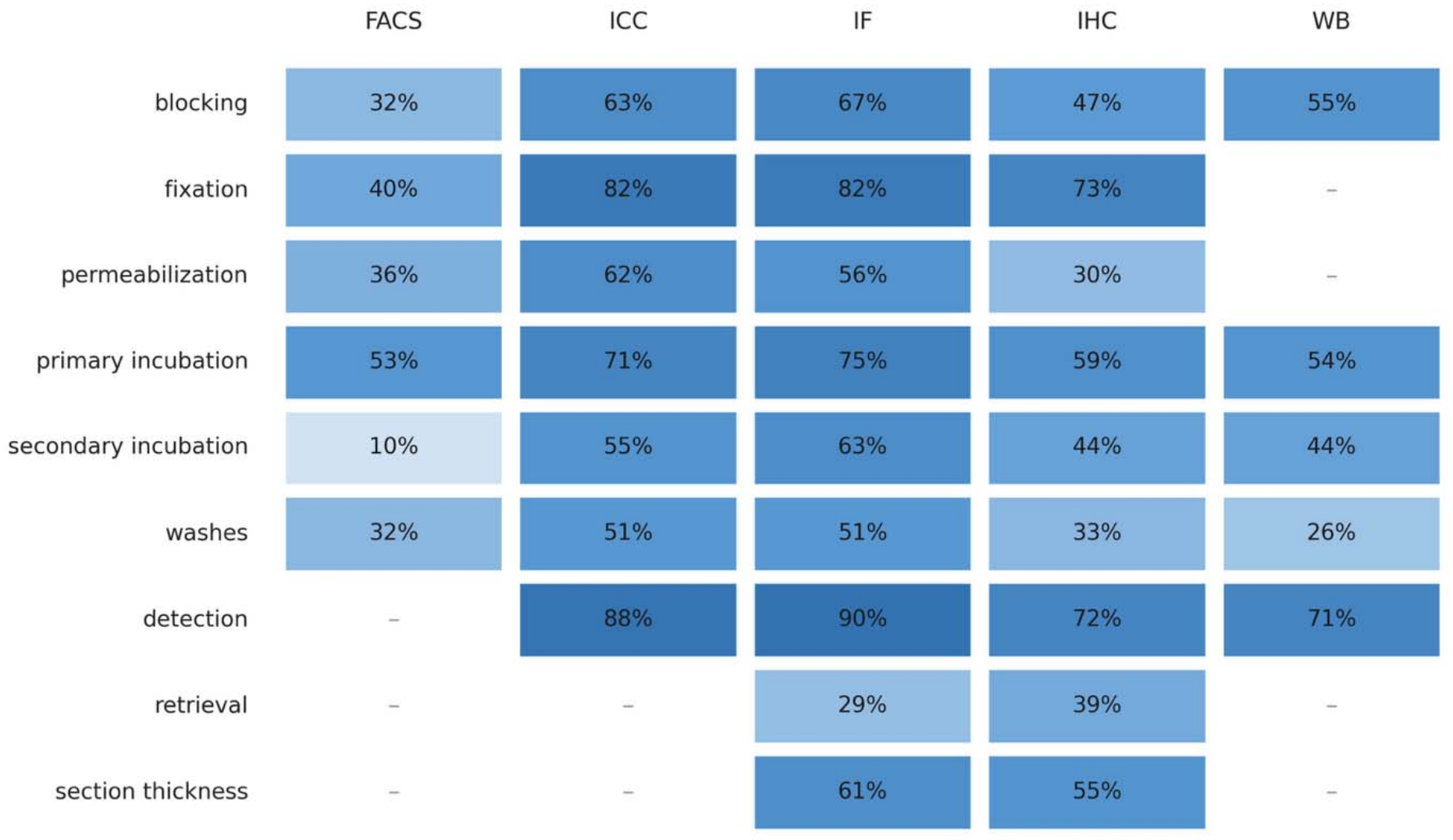
Share of protocols that specify each step, by technique. Each cell is the share of the protocols to which that step applies whose text gives the step’s conditions, rather than merely naming the step. Darker is a higher share. A dash marks a step that is not scored for that technique, because the technique does not use it. Histology is not a column: it is IHC, IF and ICC together, which appear separately here. Unweighted, as Table S4 is, because the cell denominators differ from step to step. Unit: the protocol.

### 8. Journal requirements

Papers in journals that require antibody identification identified every primary more often than papers in journals that state no requirement (odds ratio 1.67, 95% CI 1.18 to 2.35, adjusted for field; Table S6). At the antibody level, adjusted for field and technique, the odds ratio was 3.48 (2.31 to 5.26) for identification, and 12.92 (7.49 to 22.28) for validation being stated where journals require validation. Requirement was associated with both identification measures: odds ratio 3.40 (2.22 to 5.22) for an obtainable antibody (supplier and catalogue number) and 5.12 (2.72 to 9.67) for a machine-resolvable one (a well-formed RRID). Journals that only encourage these items are excluded from the contrasts (Methods).

### 9. Where the variation sits

A multilevel model (Table S9; R, lme4, unweighted; 24,697 steps) divides the variation in whether a step is described between the fixed part (step type, technique and field) and four levels: journal, paper, protocol, and the residual within a protocol. Journals differed little before adjustment, accounting for 3.8% of the variation in whether a step is described, and once step, technique and field were modelled the journal component was at its boundary of zero. In that model the fixed part (step type, technique and field) accounted for 24.5% of the variation, papers for 18.1%, protocols within papers for 12.3%, and the largest share, 45.0%, remained at the level of the individual step.

Whether a step is specified with its conditions divides in the same way (fixed part 19.3%, journal 0.0%, paper 19.3%, protocol 13.4%, within 48.0%), as does a cumulative-logit model of the three-level step outcome (fixed part 19.6%, journal 0.0%, paper 17.8%, protocol 13.4%, within 49.2%).

This concerns protocol description; journal policy was associated with antibody identification (Section 8). Journals sit almost entirely within one field each (Table S1), so the result means that journals add little beyond field and technique, not that journals do not matter.

### 10. Robustness

#### Buffer rules

With the two buffer rules applied (Methods; Table S18), the share of papers with every protocol complete under the essential-steps rule rises from 3.5% to 4.2% in cancer and from 9.2% to 11.4% in immunology, and is unchanged in neuroscience at 27.4%; for all fields it rises from 13.4% to 14.3%. Full reproducibility rises from 7.9% to 8.1% (cancer 2.5% to 2.8%, immunology 5.0% to 5.4%, neuroscience unchanged at 16.2%). The primary figures use the scoring as fixed on 29 September, before the analysis.

#### Unread supplementary material

Excluding the 115 papers (Table S18) whose reading cites supplementary material it did not take in changes the headline figures by less than half a percentage point (largest change: identification of every primary, 41.2% to 41.5%; Methods).

#### Estimators and the evidence definition

The steps-specified figure was computed under three estimators (the per-paper mean, the per-protocol mean and pooled slots), each under both evidence definitions, inherited and own-evidence, except that the per-protocol mean was not computed with inherited evidence, giving five readings of the same quantity (Figure S1; Table S10). Across the five, the figure ranges from 38.4% to 47.8% in cancer, 34.5% to 41.7% in immunology and 53.1% to 64.8% in neuroscience, and from 42.2% to 51.5% for all fields. The order of the fields does not change under any estimator or either definition: neuroscience specifies the most, cancer next and immunology the least.

#### Fewer than one in ten

Full reproducibility stays below one paper in ten under every sensitivity analysis (Table S18), from 7.9% in the primary analysis to 8.3% under the buffer rules with supplements fully read only. The upper bound of the 95% interval reaches 10% in two places only: where the buffer rules and the supplement restriction are applied together (10.2%), and where the three fields are pooled by population weight rather than balanced (10.1%).

### 11. Validation

In a blinded comparison on 30 papers, the model made fewer errors than an independent human coder on five of six antibody fields. On catalogue numbers it made 6 errors in 207 antibodies against 25 for the human coder (2.9% against 12.1%).

Each disagreement was ruled against the paper by an adjudicator blind to which value came from which source (Methods).

The intervals do not overlap for catalogue number or supplier. For clone, dilution and missing antibodies, the direction is the same, with overlapping intervals. RRID is the one field where the human coder made fewer errors, 1 against 2, with intervals that overlap almost completely (Table 4; Figure 5). All 11 items ruled “both acceptable” were supplier names written two ways (for example “Cell Signaling” and “Cell Signaling Technology”). The limits of this comparison are set out in the Supplementary Methods (S-M4).

**Table 4.** Errors against adjudicated truth, by antibody field, 30 blind-coded papers.

| **Field** | **Compared** | **Agreement** | **Model errors, % [95% CI]** | **Human errors, % [95% CI]** |
|---|---|---|---|---|
| Catalogue number | 207 | 83.1% | 2.9 [1.1–6.2] | 12.1 [8.0–17.3] |
| Supplier | 207 | 86.5% | 1.0 [0.1–3.5] | 5.8 [3.0–9.9] |
| Clone | 207 | 94.7% | 0.5 [0.0–2.7] | 3.4 [1.4–6.8] |
| Dilution stated | 207 | 97.1% | 0.5 [0.0–2.7] | 1.9 [0.5–4.9] |
| RRID | 207 | 98.1% | 1.0 [0.1–3.5] | 0.5 [0.0–2.7] |
| Antibody missing | 240 | 92.1% | 1.7 [0.5–4.2] | 4.6 [2.3–8.1] |

**Figure 5.**
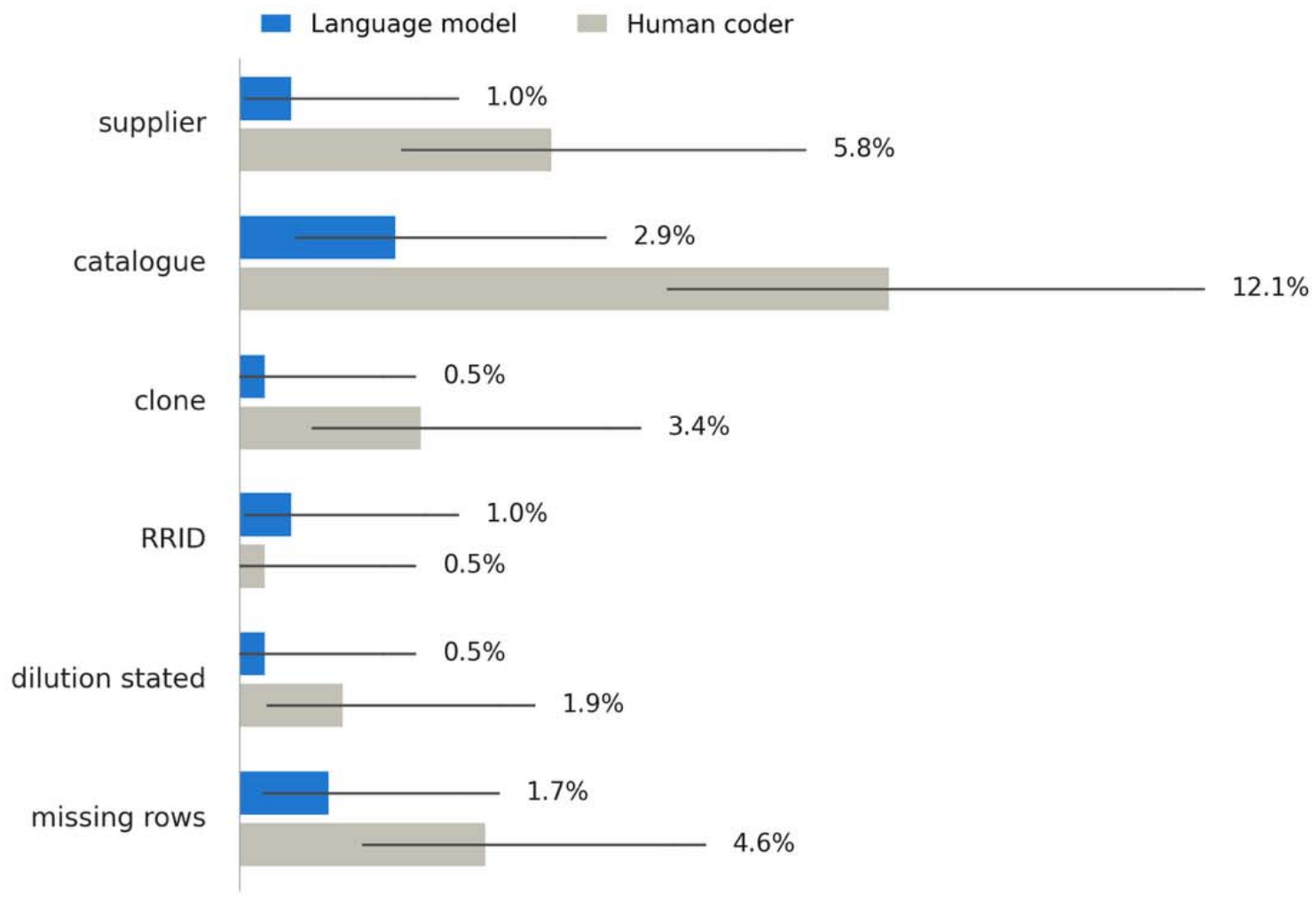
Error rates against adjudicated truth, 30 blind-coded papers. The share of compared values that an adjudicator, blind to which reading each value came from, judged wrong, shown for the language model and for an independent human coder in each antibody field. The model’s rate is the lower of the two in five of the six fields; RRID is the exception. Whiskers are exact 95% binomial intervals. Unit: the antibody-field pair; n = 207 paired antibodies, and missing rows are counted per frame antibody. Because cells on which the two readings agreed were never adjudicated, both rates are lower bounds.

#### Batch 1 and the limits of human re-checking

Only the linking of a dilution to its antibody has a measured error rate. In two review sets of about 200 and 450 antibodies recorded as having no stated dilution, ten items per set for which a dilution had been recorded were interleaved and all were judged correct (a random re-check of recorded values, not a planted-error audit), giving a one-sided 95% bound of 25.9% on the *detected* error of recorded dilutions. A planted-error audit of the batch 1 verification form bounds how far that detection can be relied on (Table S13). Of 26 pre-filled antibody-table values altered without the verifier’s knowledge, none was corrected (0 of 26; exact 95% CI 0.0 to 13.2%). Of 22 values blanked, 6 were filled (27.3%, 95% CI 10.7 to 50.2%), and 4 were filled with the value the record held (18.2%, 95% CI 5.2 to 40.3%); by character-for-character agreement 3 were (13.6%, 95% CI 2.9 to 34.9%). Twelve planted items in protocol steps were not scored; the rates cover the 48 antibody-table items. A single verifier reliably acts on a missing value and does not reliably notice a wrong one, and the re-check above asked for exactly the second kind of judgement, so bounds of this kind should be read as bounds on detected error only.

#### Protocol steps

R.B. also coded the steps of every protocol in the 30 papers, and his coding was compared with the machine’s cell by cell. Of the 374 step cells compared, 46 were disagreements that could be adjudicated against the papers (Table S12, panel B). The machine’s reading was judged correct in 26 of those 46 (56.5%, 95% CI 41.1 to 71.1), the independent reading in 15 (32.6%, 19.5 to 48.0), and neither in 5. Against all 374 compared cells, the machine was wrong in 20 (5.3%, 3.3 to 8.1) and the independent reading in 31 (8.3%, 5.7 to 11.6). Because cells on which the two readings agreed were not adjudicated, both rates are lower bounds. Under the buffer rules (Section 10), three of the five cells where neither was right become cells where the machine was right: it is then correct in 29 of 46 (63.0%, 47.5 to 76.8) and wrong in 17 of 374 (4.5%, 2.7 to 7.2). Most of the machine’s errors on permeabilisation came from filing the step under another protocol of the same paper (Methods).

### 12. The re-read, and what it measures

Of the 202 papers listed for re-reading, 185 had a usable pair of readings. The list was not a random sample of the corpus; it was built from three strata, assigned by a script before re-reading. In 125 papers (class C), a supplementary file carrying antibody or Methods content was not already represented in the first reading, so the reading could change. Sixty papers were a random audit sample, drawn under a fixed seed and allocated across the fields in proportion, from classes A and B: papers whose supplements held no such content, or whose content the first reading had already taken in. The remaining 17 were the blind-coded papers, scored in Section 11. The full stratum table is Table S11.

The audit sample is the estimate that generalises. In it, 91.7% of papers had at least one measured field change, but the movement was small in aggregate: +28 primary antibodies, +2 resolving identifiers and −14 stated dilutions across 60 papers. On the papers that stand for the rest of the corpus, the second reading leaves the first reading’s records substantially intact.

The class C stratum is a targeted correction rather than an estimate. In it, 90.4% of papers changed, and the movement is large: +436 primary antibodies, +276 resolving identifiers and +398 stated dilutions across 125 papers. Because these papers were selected because their readings could change, the figure is a bound from a sample selected on the property being measured, not an estimate of the corpus, and no printed figure is adjusted on the strength of it.

The second reading judged 3 of the 185 compared papers not to use antibody staining at all. They remain in the corpus and in every estimate (Methods).

## Discussion

### Principal findings

Across three fields, papers report which antibody they used far more often than how they used it (Table 3). Few papers give enough for every staining protocol to be repeated (Table 3), and fewer still also identify every antibody (Figure 1). The definition of completeness changes the comparison between fields and between techniques more than it changes the overall level. Under either rule most papers fall short (Figure 1), but which field or technique looks best depends on whether a step that is never mentioned counts against a protocol (Figures 1 and 3). Journal identification requirements were associated with identification: antibodies in papers from journals that require it had about three and a half times the odds of being identified (OR 3.48; Section 8). The Key Resources Table or STAR Methods format was not significantly associated with identification after adjustment for field, a comparison with limited power.

### Comparison with earlier audits

Earlier audits found that many research resources cannot be identified from the papers that used them (Vasilevsky et al., 2013) and that rigour criteria are addressed unevenly across journals (Menke et al., 2020). For antibodies, Vasilevsky et al. (2013) found 44% identifiable, 39% in immunology and 44% in neuroscience. In our papers from 2021 to 2025, 53.8% of primary antibodies were identified in immunology and 70.7% in neuroscience (Section 5); the two studies’ criteria differ, so this is a comparison, not a measured trend. The identifiers (i.e. RRIDs) introduced in response have been taken up far less: 13.3% of primary antibodies carry a resolvable RRID, and in 3.6% of papers every primary does (Section 2), so identification still rests almost entirely on catalogue numbers. Kroon et al. (2022) found that western blot methods often omitted the blocking step and the antibody labelling protocol; our results extend that to five techniques and show where the gap lies: mostly in steps that are never mentioned, except for the incubations, which are often named without their conditions (Section 7). Randomised and before-and-after studies of reporting checklists found small effects on reporting (Hair et al., 2019; NPQIP Collaborative Group, 2019). Our cross-sectional association between journal requirements and identification is consistent with requirements mattering for what they ask about, but cannot show it. The journal requirements we coded concern identification and validation, and they were associated with both (Section 8); we did not code requirements for the conditions of use, so the data cannot say whether asking for protocol detail would change what is reported.

We report two identification measures because a supplier with a catalogue number is not equivalent to an RRID (Section 2). A catalogue number lets a reader order the reagent today, but it belongs to one supplier’s catalogue, is printed in inconsistent forms, and can be discontinued or reassigned, so software cannot reliably resolve it and a reader may not be able to identify the correct reagent years later. An RRID is a persistent identifier that resolves to the same record whatever happens to the product (Bandrowski et al., 2016). A paper that gives catalogue numbers without RRIDs is therefore reproducible by a reader now, but not traceable by machine or over time.

### A language model as the audit instrument

A language model, checked against blinded human coding, read 1,200 papers at the level of individual protocol steps, and it was at least as accurate as a trained human coder. That makes audits of this depth practical at a scale no hand-coded study has reached.

#### What has been done before

Automated reporting audits exist, but none reads protocols step by step.

- *SciScore* used conditional random fields to find antibodies, cell lines and organisms in the methods of about 1.6 million PubMed Central papers. It scored whether each resource was identifiable and built a journal-level Rigor and Transparency Index (Menke et al., 2020). It detects whether an antibody is identifiable. It does not read how the antibody was used, and its code is not open.
- *rtransparent* applied open-source, rule-based tools to 2.75 million open-access PubMed Central articles. It measured data and code sharing, conflicts of interest, funding and registration (Serghiou et al., 2021). Those indicators are whole-paper statements, not experimental detail.
- *Large language models* have recently been used to audit reporting checklists. A zero-shot model assessed CONSORT reporting in 21,041 open-access trials and agreed with experts on 91.7% of decisions in a 70-article validation set (Srinivasan et al., 2025). Other evaluations are more cautious. When three models scored CONSORT compliance of the same published trials, any single model was an unreliable substitute for another at the item level (Tsybulnik et al., 2026). Four models overestimated adherence to PRISMA 2020 relative to human experts (Forero et al., 2025). Giving models a structured PRISMA checklist raised their accuracy substantially, but false positives remained common enough that the authors conclude human expert verification is still essential (Kataoka et al., 2026).

To our knowledge, this is the first audit to extract the conditions of each step of each staining protocol, with a verbatim evidence sentence for every value, across fields and techniques. A PubMed search on 15 December 2026 found no study that extracted the conditions of laboratory protocol steps from published papers; the nearest automated work extracts key resources from tables (Ozyurt and Bandrowski, 2025) or scores whether resources are identifiable (Menke et al., 2020).

The design choices that made the reading checkable matter as much as the model. These were: an evidence sentence for every value; a frozen codebook; blinded adjudication; a fingerprinted data freeze; and independent recomputation of every headline figure.

#### The statistics were computed by code, not by the model

A language model wrote the analysis code, but every statistic in this paper was computed by scripts (Python, and R for the variance partition) from frozen, fingerprinted inputs, and none was calculated, derived or rounded by the model in text. The headline estimates were then recomputed independently by a co-author (R.B.) in IBM SPSS Statistics 31 Complex Samples, using the same data and sampling design and a different program and method of interval estimation; every per-field and per-technique estimate extracted from his output agreed with ours to the precision SPSS displays (Methods). This separation, with the model writing code and people and a second program checking the numbers, is what we would recommend to anyone using a language model for an audit of this kind. Our own record shows why: most numerical errors we found during the work came from scripts given the wrong input or estimator, and they were found because every printed number is recomputed and checked against a register rather than read once.

#### What the gaps mean for models that learn from the literature

The methods sections audited here are also training and retrieval material for language models that are now asked to draft experimental protocols. When language models were used to convert published synthesis procedures into executable instructions, the published procedures were often too ambiguous to follow exactly and had to be approximated, and early translations had missing steps (Pagel et al., 2026). A model cannot recover a condition its sources do not state; it can only supply a typical value. Models trained on model-generated text also lose the less common parts of the original distribution first (Shumailov et al., 2024); in protocols, those are plausibly the lab-specific conditions that matter most. Our results therefore describe, by technique and by step, what a model reading this literature would have to guess (Sections 6 and 7): a protocol states the conditions of only 50.5% of its applicable steps (Section 2), and a model would have to supply the rest. They also show the limits of the remedy. A model can check a manuscript for missing conditions, as the Gap Checker for Antibody Protocols (G-CAP; Benbenishty, 2026) released with this paper does (What this suggests, item 5), but its own reading has to be checked in turn. Evaluations of model-based reporting checks conclude that human verification remains essential (Kataoka et al., 2026). Our validation adds that the human check is itself imperfect: in our blind comparison the model was at least as accurate as a human coder, and the planted-error audit showed that a human verifier does not reliably catch altered values (Section 11). Checking therefore needs, as demonstrated here, evidence sentences and independent recomputation, not a second reader alone. Better tools for evaluating such checks are needed as well: a reference set of papers whose protocol conditions have been verified independently would let any checker, human or model, be measured against the paper rather than against another reader.

#### Complete reporting also has practical limits

Protocols drift during a study as people come and go, and one laboratory that repeated its own published work found that its protocols had gradually diverged (Baker, 2016). Recording every change is realistic only when documentation is captured as the work is being conducted, which is why the European Commission report recommends securing documentation and quality at the earliest stage of research, before results exist (Baker et al., 2020). Structured, tool-assisted recording at the bench could make that routine, and the same kind of reading we used here could check the record before a paper is written.

##### What this suggests

1. *A reporting standard for protocols.* Antibody identity has reporting standards (MDAR, RRIDs, the Key Resources Table), and it is the better-reported half: 69.1% of primary antibodies were identified, while a protocol gave conditions for half of its applicable steps (50.5%), and journal requirements were associated with identification but not with protocol reporting (Section 8). The protocol has no equivalent standard. Repositories and protocol journals give room for the detail a methods section leaves out: protocols.io hosts step-by-step protocols that can be shared and cited (Teytelman et al., 2016), and journals such as JoVE, Nature Protocols, Bio-protocol and STAR Protocols publish methods as articles in their own right. But depositing a protocol is voluntary, its format is free, and a general protocol does not record the conditions a particular experiment used. A minimum standard could list, for each technique, the steps that apply and the conditions each must state, and ask for them in a structured form, in the paper or in a linked repository record, that can be checked line by line, as a Key Resources Table is. The codebook deposited with this paper is one starting point for such a list. The standard itself should be set by the communities that use each technique, as the Landis items and the ARRIVE guidelines were for study design.
2. *More audits of this kind.* This audit shows that auditing protocols step by step is feasible at scale. The same approach can audit other wet-lab methods, such as qPCR, western blot normalisation or flow-cytometry gating, at the step level. It can also be repeated each year to track change. Our results show where such audits, and any standard, should look first: steps that are never mentioned, incubations that are named without their conditions (Section 7), and identifiers, since identification still rests on catalogue numbers rather than RRIDs (Section 2).
3. *Before submission.* Authors could run a check of their own methods with a tool such as G-CAP and see which steps lack conditions and which antibodies lack identifiers, while the protocol is still at hand.
4. *In review.* Journals and reviewers could use the same check to ask for specific missing details, instead of a generic request to complete a checklist. Our results suggest checklists alone move identification but not protocol reporting (Section 8).
5. *An open tool.* We are releasing the Gap Checker for Antibody Protocols (G-CAP), an open-source checker built from the same extraction rules and completeness rules as this audit. It applies them to a single manuscript and lists the steps and antibody details that may be missing, each with the sentence it rests on (Benbenishty, 2026; code under AGPL-3.0, rule files and data under CC BY 4.0; https://github.com/CiteZero-Ltd/protocol-gap-checker, release v0.1.0, https://doi.org/10.5281/zenodo.25336302). It is designed to run with a hosted model or with a local model, so that unpublished text need not leave the author’s computer; its accuracy with a local model was not measured: an 8-billion-parameter model (qwen3:8b) completed the check on a laptop, with every quotation verified, but missed items. We measured v0.1.0 on 30 open-access papers not used in its development, drawn at random from the audit pool (12 cancer, 9 immunology, 9 neuroscience), against the audit’s own reading of the same papers. The plan was fixed before the sample was drawn and the results were scored once. The model was Claude Opus 5.5; 2 of the 30 papers were declined by it and re-run on Claude Opus 5. Every disagreement was ruled by one author (A.B., the tool’s developer), blind to which reading was G-CAP’s. G-CAP found 623 of 642 primary antibodies. For the antibodies it found, it flagged every detail that was missing in the reference reading; the 19 antibodies it missed held 47 missing details that it did not report. It flagged 88 of 91 missing protocol steps; 88 of its 93 step flags were correct. For clones, RRIDs and dilutions, 97–98% of its flags were correct, but only 138 of 185 for catalogue numbers and 22 of 63 for suppliers, mostly where the detail was given only in a table or a supplementary file. Its findings are therefore worded as possible gaps to check, not as verdicts. Because only disagreements were ruled, errors that G-CAP and the reference reading share are not counted, and these figures may overstate its accuracy. These figures were computed by G-CAP’s own scoring script and are reported from the v0.1.0 release, with their intervals, rather than from this audit’s number register.

The model should assist, not replace, a human reader. The evidence sentence makes each value checkable, and the human checks are what make the audit’s numbers credible.

### Limitations

- **The journals were chosen, not sampled.** Papers were drawn at random within the journals the authors selected (18 to 29 per field); the results describe these 60 journals, not the literature as a whole (Methods).
- **Open access only.** In subscription journals, the open-access papers are a self-selected subset.
- **One reading, by a language model.** Every reported figure rests on one reading of each paper, by one of two models, and model is largely confounded with field (Methods). Its accuracy was checked on 30 blind-coded papers, a small sample, with the antibodies drawn from the model’s own list, so an antibody it missed entirely could not count as an error (Section 11). A second reading of 202 papers, 185 of them comparable, with a later prompt version, measured the accuracy of the first reading; it does not replace or adjust any printed figure (Section 12).
- **Human checks measure detection, not truth.** In the planted-error audit the verifier corrected none of the altered values, so the re-check of recorded dilutions bounds detected error only (Section 11).
- **The completeness rule is lenient by design.** Under the essential-steps rule a step that is not mentioned does not count against a protocol; the all-steps rule is reported beside it because the two rules rank fields and techniques differently.
- **Some comparisons have little power.** The comparison of papers with a Key Resources Table or STAR Methods rests on 111 papers, and one contrast on four.
- **The errors run one way.** Among the 103 adjudicated antibody-field disagreements the model called a recorded detail absent 12 times and reported a detail the paper did not give once; among the 46 adjudicated step cells it called a step unmentioned 12 times against 2 the other way. The human coder erred in the same direction, 30 against 2 on antibody fields and 20 against 7 on steps, though his commonest error was a different one: a wrong value, 31 times. Because the dominant error is to miss a detail that is there, the completeness and identification figures in this paper are more likely to understate reporting than to overstate it (Table S12, panel C).
- **The variance partition is** unweighted (Section 9).
- **Association, not causation.** Journal policy and field overlap, and the design cannot separate them fully.
- **The older instrument may flatter two fields.** On the seven bridge papers where the two instruments disagreed, correcting the reading of the first instrument against the adjudicated list moved the recorded proportions by at most -5.63 percentage points for dilutions stated, -1.41 points for every primary identified and -1.41 points for full reproducibility. These seven papers were selected because the instruments disagreed on them, so these figures are a worst case rather than an estimate, and they are not scaled to the corpus. No printed figure is adjusted.
- **Provenance of the reading inputs is incomplete.** Each reading records a hash of its input. For 465 of the 1,200 papers (38.8%) the hash identifies a bundle that still exists; for 405 it identifies bytes that no longer exist in any file or archive we hold; 109 readings recorded a digest of the extracted text rather than of a file; and 221 recorded no hash. The proportion recoverable differs sharply by field (neuroscience 323 of 400, cancer 76, immunology 66) because the practice of hashing inputs was adopted during the study rather than at its start, which has the same origin as the instrument confound. For four papers the exact input cannot be regenerated: three (PMC11374719, PMC12971484, PMC8759291) were read from bundles deliberately augmented with supplementary material or an antibody table and not kept, and one (PMC11233602) records only a digest of the extracted text. The environment in which the September readings were produced (interpreter and library versions) is not recorded.
- **Details given by reference were not followed.** A step that a paper gives only by citing another paper or a repository protocol scores as not specified, and a dilution given as “as recommended by the manufacturer” counts as no amount. Citing a complete external protocol, for example on protocols.io, is arguably the best practice, and such papers may be more repeatable than their scores suggest. Following each citation would mean reading the cited source and checking its completeness for the experiment at hand; we did not do so. A manufacturer’s datasheet is a weaker reference, because it changes between lots and over time.
- **Serum used as a staining reagent was not always counted.** By a reading of the papers’ text, not only of how reagents were classed, serum was used as a staining reagent in 9 papers; the extraction counted it as a primary antibody in 1 and did not in the other 8. Counting those would add primaries that cannot be identified, since a patient’s or an animal’s own serum has no vendor, catalogue number or clone, so it could only lower the identification and full-reproducibility estimates. At most 2 of the 1,190 papers could change their identification status, and none could change its full-reproducibility status. Separately, 1 paper (PMC11141242), whose only primary reagents are patient serum and cerebrospinal fluid, has no reagent classed as an antibody and so is outside the 1,190; counted, it would enter as a failure.

### Conclusions

In three fields of biomedical research, antibody staining is reported well enough to identify the reagent far more often than to repeat the procedure (Table 3; Figure 1). Identity is the half that has standards, journal requirements and identifiers, and it is the better-reported half; the protocol has none of these, and it is where most of what a reader needs to repeat a stain is missing. We expect the same gap in other techniques whose results depend on conditions a methods section can leave out, but this audit did not measure them; the step-level approach used here can.

Closing the gap needs two things. The first is a standard that says, for each technique, which conditions a protocol must state, set by the communities that use it. The second is a record kept at the bench as the work is being conducted, so that those conditions can be reported without being reconstructed afterwards. A language model, checked against blinded human coding, with every statistic computed by code and the headline estimates recomputed in a second program, can audit reporting at the level of individual protocol steps and at scale. The same check can be run by authors before submission and by journals in review, and the open tool we release is meant to make that practical.

## Data and code availability

The analysis code (Python, R and SPSS syntax), the scripts that read the papers and fetch them from PubMed Central, and the run order from the frozen inputs to every reported number are available at https://github.com/CiteZero-Ltd/antibody-reporting-audit under the GNU Affero General Public License v3.0, and the release used for this paper is archived at Zenodo (https://doi.org/10.5281/zenodo.25326249). The data are archived at Zenodo (https://doi.org/10.5281/zenodo.25324910) under a Creative Commons Attribution 4.0 licence, except the sentences quoted from the audited papers, which remain under each article’s own licence (listed per paper in the deposit). They include the codebook and prompts, the extraction records with the verbatim evidence sentence for each value, the sampling frames, strata and weights, the adjudication and blind-coding sheets, the journal-policy coding with source URLs and, where captured, quotations, the number register and the SHA-256 manifests. The full texts of the audited papers are not redistributed; the list of PMC identifiers and the fetch script allow them to be retrieved from the PubMed Central open-access subset.

## Author contributions

A.B. conceived and designed the study, developed the codebook and the extraction and analysis pipeline, directed the language-model reading and all analyses, reviewed the literature, adjudicated every disagreement, carried out the verification and hand checks, and wrote the manuscript. R.B. contributed to the literature review, coded the blind validation sample, recomputed the headline estimates and the journal-policy models in IBM SPSS Statistics, and reviewed and edited the manuscript. Both authors approved the final manuscript.

