## Supplementary Material for "Fewer than 1 in 10 papers report antibody staining completely enough to repeat it: an audit of methods reproducibility in 1,200 papers in cancer biology, immunology and neuroscience"

---

#### Supplementary Methods

##### S-M1. The sampling frames and the three searches

Publication window, open-access restriction, stratification and the exclusion of a paper drawn for an earlier field are common to all three field searches:

- Publication dates 2021-01-01 to 2025-12-31, split into two windows, 2021-2023 and 2024-2025, sampled separately.
- **Open access only.** Every field’s frame is restricted to the PMC Open Access subset, so every drawn paper could be fetched in full with its supplements. Checked 2026-09-25: all 550 PMCIDs ever drawn for immunology are in the OA bucket and every one has article text on disk; none was silently lost at fetch.
- Research articles only; reviews, editorials, comments, letters, case reports, errata and retractions excluded (by different mechanisms per field, below).
- Stratified by journal group, sampled at random with a recorded seed and checksum, non-proportional allocation with sampling weights recorded per stratum-window.
- A paper drawn for an earlier field is excluded from the later fields’ frames.

Frame sizes were 11,976 open-access articles in cancer, 36,523 in immunology and 38,913 in neuroscience, 87,412 in all.

###### Cancer (searched in PMC, 2026-09-14)

```
oa:             ("Mol Cancer"[ta] OR "J Exp Clin Cancer Res"[ta] OR "Nat Commun"[ta] OR
                 "Sci Adv"[ta] OR "Elife"[ta] OR "PLoS Biol"[ta] OR "Cell Rep"[ta])
                AND "Neoplasms"[mh]
hybrid_cancer:  ("Cancer Cell"[ta] OR "Cancer Discov"[ta] OR "Nat Cancer"[ta] OR
                 "Cancer Res"[ta] OR "Oncogene"[ta] OR "Cancer Lett"[ta] OR
                 "Cancer Immunol Res"[ta] OR "Mol Cancer Ther"[ta])
                (no MeSH filter: every paper in these journals is cancer research)
hybrid_general: ("Nature"[ta] OR "Science"[ta] OR "Cell"[ta] OR
                 "Proc Natl Acad Sci U S A"[ta] OR "EMBO J"[ta])
```

```
                AND "Neoplasms"[mh]

each:  AND "open access"[filter]
       AND 2021/01/01:2023/12/31[dp]   (or 2024/01/01:2025/12/31[dp])
       NOT (correction[ti] OR erratum[ti] OR corrigendum[ti]
            OR retraction[ti] OR retracted[ti] OR addendum[ti])
       NOT preprint[filter]
```

Draw: 500, seed 20260914, checksum `d791f82e7102dcb5`. The draw used is the cancer manifest in the deposit, whose stratum counts sum to 11,976, the cancer frame. A second export under the same seed (checksum d6db5d165c09ecc2) sums to 10,904 and contributed no paper to the corpus. A further 26 cancer papers entered as top-ups from the same exported frame, as for immunology.

##### Immunology (searched in PubMed, 2026-09-18)

```
A_core:        "Immunity"[ta] OR "Nat Immunol"[ta] OR "J Exp Med"[ta] OR "Sci
 Immunol"[ta]
               OR "Cell Mol Immunol"[ta] OR "Mucosal Immunol"[ta] OR "J Immun
ol"[ta]
               OR "Eur J Immunol"[ta] OR "Immunology"[ta] OR "Immunohorizons"
[ta]
B_clinical:    "J Allergy Clin Immunol"[ta] OR "Clin Exp Immunol"[ta] OR "All
ergy"[ta]
               OR "J Autoimmun"[ta]
C_tumour_haem: "J Immunother Cancer"[ta] OR "Blood"[ta]
D_frontiers:   "Front Immunol"[ta]
E_general:     "Nat Commun"[ta] OR "Sci Adv"[ta] OR "Elife"[ta]
               OR "Proc Natl Acad Sci U S A"[ta] OR "Nature"[ta] OR "Science"
[ta] OR "Cell"[ta]
               AND ("Immune System Phenomena"[mh] OR "Immune System Diseases"
[mh]
                    OR "Immunity"[mh] OR "Lymphocytes"[mh] OR "Cytokines"[mh]
                    OR "Antigens"[mh] OR "Immunotherapy"[mh] OR "Inflammation
"[mh])

each:  AND <year>:<year>[dp]
       AND "journal article"[pt] NOT review[pt] NOT editorial[pt] NOT comment
[pt]
       NOT letter[pt] NOT "case reports"[pt] NOT retracted[pt]
       AND "pubmed pmc open access"[sb]
```

Draw: 500, seed 20260918, checksum `253a63a0fcea4537`, then top-ups recorded in the wave files.

##### Neuroscience (searched in PubMed, 2026-09-25)

```
A_core:       Nat Neurosci, Neuron, J Neurosci, Brain
B_clinical:   Ann Neurol, Alzheimers Dement, Acta Neuropathol, Brain Pathol
C_specialist: J Neuroinflammation, Glia, Mol Neurodegener, Neurobiol Dis, J N
eurochem,
```

```
              Acta Neuropathol Commun, Mol Brain, Fluids Barriers CNS
P_psychiatry: Mol Psychiatry, Biol Psychiatry, Neuropsychopharmacology, Trans
l Psychiatry
D_frontiers:  Front Cell Neurosci, Front Mol Neurosci, Front Aging Neurosci,
Front Neurosci
E_general:    Elife, Nat Commun, Cell Rep, Proc Natl Acad Sci U S A, Sci Adv
              AND ("Brain"[MeSH] OR "Neurons"[MeSH] OR "Neuroglia"[MeSH] OR
                   "Central Nervous System"[MeSH] OR "Nervous System Diseases
"[MeSH] OR
                   "Neurosciences"[MeSH])

each:  "<journal>"[Journal] AND English[Language] AND "pubmed pmc"[sb]
       NOT Review[pt] NOT Editorial[pt] NOT Comment[pt] NOT Letter[pt]
       NOT "Case Reports"[pt] NOT Retraction[pt] NOT "Retracted Publication"
[pt]
       AND ("<start>"[Date - Publication] : "<end>"[Date - Publication])
```

Draw: 1,050, seed 20260927, checksum `585a3b3aeb79bfee`, screen-order checksum `514cf1741a4f3797`; extension block of 350, seed 20260928, checksum `c6f4d15addba17d7`. Two earlier draws, seeds 20260925 and 20260926, were superseded and are kept with their reasons.

##### Differences between the field searches

- Cancer searched PMC; immunology and neuroscience searched PubMed. The OA restriction is expressed three ways (`"open access"[filter]` in PMC, `"pubmed pmc open access"[sb]` in PubMed, and a per-record check against the OA bucket for neuroscience), all aimed at the same population.
- Non-research exclusion was by title in cancer, by publication type in immunology, and by publication type plus per-record metadata in neuroscience. Residual non-research items in cancer and immunology were caught at screening and never read.
- Domain restriction by MeSH was applied only to general journals in all three fields.

**Article types and retractions.** Non-research items were excluded by title in cancer, by publication type in immunology, and by publication type together with a per-record metadata check in neuroscience, which removed 1,323 records by type, 30 in meeting-abstract supplements and 1 addendum title. Residual non-research items in cancer and immunology were caught at screening and never read. Retracted papers were excluded at the search in all three fields: by title in cancer, by publication type in immunology, and by publication type and per- record metadata in neuroscience.

The search queries and draw manifests, with their seeds and checksums, are in the data deposit.

---

**Table S-M1.** The three searches, stage by stage

| Stage | Cancer | Immunology | Neuroscience | All |
| --- | --- | --- | --- | --- |
| Sampling frame | 11,976 | 36,523 | 38,913 | 87,412 |
| Random draw, screened in full | 500 | 500 | 930 | 1,930 |
| Qualifying in the draw | 374 | 351 | 400 | 1,125 |
| Qualifying from the top-up | 26 | 49 | 0 | 75 |
| Qualifying papers in all | 400 | 400 | 400 | 1,200 |
| Read, no antibody staining | 2 | 18 | 138 | 158 |

The top-up rows are the papers drawn after the first screen fell short of the 400 a stratum needed; neuroscience needed none. The last row is papers that qualified on title and abstract, were read in full, and carried no antibody staining after all; they stay in the denominator of the screening account and out of the corpus.

#### S-M2. Coding rules and the scoring code

##### The derivation rules

Coding followed one versioned rules document (version 3, in the deposit), approved before the analysis. It fixes, in 11 sections: which steps are asked for a given technique; the code each asked step takes; the protocol-level fields asked directly; the aggregate columns computed per protocol; the antibody identification levels; the non-qualifying reasons; the supplement status; and how detection is derived as two codes from the same five facts. It also records two things that were dropped, the antibody-to-protocol link and some fields of an earlier data format, so the rules document what was decided against as well as for.

##### What counts as a reagent to score

This rule removed 1,051 non-antibody reagents from the scoring set. It makes the identification measure a measure of antibodies rather than of everything listed in a reagent table: dyes, ligands, specimens and other materials appear in antibody tables and are not antibodies.

##### The two gates, and why the denominator is 1,190

A paper is scored only if it has **at least one primary antibody** and **at least one protocol carrying a scorable step**. Ten of the 1,200 qualifying papers fail the first gate: six have no reagent rows at all, and four have rows the `role` column calls primary whose reagent class is not an antibody.

| Paper | Class of its primaries |
| --- | --- |
| PMC10291268 | `other` |
| PMC10985061 | `other`, `labelled_ligand` |
| PMC11141242 | `patient_specimen` |
| PMC11628921 | `viability_dye` |

The deposited `antibodies.csv` has no `reagent_class` column, so the deposit carries a second file that adds it; filtering `role=primary` and `reagent_class=antibody` there returns the 1,190. Table S8 gives the gates again beside the measures they govern.

##### The autoantibody rule

Where a paper’s primary reagent is a patient specimen containing autoantibodies rather than a catalogued antibody, that reagent is not identifiable in the sense the measure intends. **The rule is disclosed and not applied.** Applying it was tested first: of the papers it reaches, one was already counted, and of those not counted, two currently pass identification and none passes full reproducibility, so applying it could not move the fully reproducible figure at all. One of the papers it reaches, PMC11141242, is outside the 1,190 already, its primaries being patient specimens.

##### Dilution: counted

The dilution measure is **counted**: a dilution is specified when an amount is given in one of the ten accepted forms set out in the coding rules. A dilution stated without an amount a reader could use, including one given only in a native unit, is not counted as specified; Table S16 reports how often that happens rather than folding it into the dilution figure.

##### Inheritance: “as described above”

A step described once and referred back to is **credited** where the reference is explicit. A paper that writes out a wash in its first protocol and then refers to it is not penalised in the second. The robustness of this choice is the inherited-against-own-evidence contrast in Table S10 and Figure S1, which is the largest single source of estimator spread in the paper.

##### Essential steps

Not every step counts against every technique. The essential steps used in scoring:

| Technique | Essential steps |
| --- | --- |
| WB | blocking, detection, primary incubation |
| IHC | blocking, detection, fixation, primary incubation |
| IF | blocking, detection, fixation, primary incubation |
| ICC | blocking, detection, fixation, primary incubation |
| FACS | primary incubation |

Two further steps are conditional rather than fixed. A **secondary incubation** is essential only where the primary needs one, which for flow cytometry means an unconjugated or biotinylated primary. **Antigen retrieval** is essential only for IHC, IF and ICC, and only where the preparation calls for it: `archival_clinical`, `ffpe`, `tissue_microarray`. Table S5 shows how much of the essential-steps rule’s completeness rests on a step not being mentioned at all.

##### The two Measures rules

Completeness is reported under both rules throughout, never one alone. **The essential-steps rule** counts a step as met when the paper does not mention it, which was the rule defined on 29 September before the analysis. **The all-steps rule** requires every essential step to be specified. The two are given side by side in Tables S2 and S3 because the difference between them is itself a finding: it measures how much of the reported completeness rests on silence.

**A note on dates and rule names.** The two completeness rules were fixed on 29 September 2026, before any analysis, and are named here by what they require: the **essential-steps rule** and the **all-steps rule**. Where this supplement says *the September scoring*, it means the scoring as frozen on that date, which is a point in time and not a third rule.

#### S-M3. Journal-policy coding

Each journal’s public instructions were read and coded against a fixed list of items. The first of the two coding files is `journal_policy/policies.csv`, one row a journal-and-item pair: **184 rows, 23 journals, 8 items**, every journal carrying all 8 items.

**The coding lives in two files, and both are needed.** The analysis treats **47 journals** as policy-coded. `policies.csv` holds 23 of them; the other 24, all neuroscience titles, are coded across **9 further files**, and the analysis reads the two sources together as one set. Taken together the two sources carry **446 rows covering all 47 coded journals**: every row has a URL, 215 carry a quotation, and **all 68 rows coded `required` carry one**, so the strongest claims can be checked against the journal’s own words. Dates are the weak part of the record, as many journals publish none. Both sources are in the deposit; a reader who takes `policies.csv` alone will see only half the coding.

**Every row records where the judgement came from.** The coding holds 401 current judgements across 446 stored rows; 45 rows are superseded by a same-day re-code of five neuroscience journals, and are kept rather than dropped. Every one of the 446 rows carries a URL, 215 carry a quotation from the page, and 39 carry the date the page was last updated. All 68 rows coded `required` carry a quotation.

**Table S-M3a.** How each policy item was coded, across the 23 journals in `policies.csv`

| Item | encouraged | mentioned, not required | not addressed | required |
| --- | --- | --- | --- | --- |
| antibody identification | 1 | 1 | 9 | 12 |
| antibody validation | 0 | 1 | 13 | 9 |
| enforcement | 0 | 10 | 0 | 13 |
| MDAR | 1 | 0 | 22 | 0 |
| protocol deposition | 9 | 2 | 11 | 1 |
| reporting summary | 8 | 0 | 1 | 14 |
| RRID | 15 | 1 | 6 | 1 |

*Note.* Counts of journals, out of the 23 whose policies are coded in `policies.csv`; each row sums to 23. **not addressed** means the instructions were read and the item was not mentioned, not that the instructions were unavailable. **mentioned, not required** means the item appears but nothing is asked of the author, which is the distinction Section 8 turns on: a journal that mentions identifiers without requiring them is coded as not requiring them. The `none` column is dropped here because it is zero for every policy item; it applies only to methods length, in Table S-M3b.

**Table S-M3b.** The methods-length limit each journal sets, in words

| Limit, words | Journals |
| :---: | :---: |
| 3,000 | 2 |
| 3,500 | 1 |
| 4,000 | 3 |
| 4,500 | 1 |
| 5,000 | 2 |
| 8,000 | 1 |
| 12,000 | 1 |
| 15,000 | 1 |
| no limit stated | 8 |
| not addressed | 3 |

*Note.* Counts of journals, summing to 23.

Of the 401 coded item-cells, 2 differ from the analysis file: the antibody-identification cells of the Journal of Neuroinflammation and Molecular Neurodegeneration read encouraged in the coding, from the BMC-wide instruction that authors are expected to describe all resources, and not addressed in the analysis file. The coded reading is the better one, and the difference does not affect the requirement variable, which is 0 for those journals either way.

The capture record and its timeline are in `journal_audit.json`, which carries the audit and the timeline of when each journal’s page was retrieved.

#### S-M4. Statistical analysis and verification

Every value in these tables has a register row naming its source file and transformation (deposited with the data, `numbers_register_2026-12-19.csv`).

##### Interval estimation

Every interval in the paper is a percentile bootstrap interval from **2,000 replicates** at **seed 20261204**, resampling clusters with replacement within each of the **28 (field, sampling cell) strata**. The unit resampled is the paper, so protocols and reagents move with their paper and the dependence between them is preserved. Where a quantity is reported for all fields together it is the **field-balanced mean** of the three fields, not a population- weighted total; these are different estimands and the paper does not mix them.

##### Models

- **Journal requirements (Section 8).** Five models, reported in Table S6 and listed again in Table S14: identification at paper and antibody level, validation at antibody level, and whether an identifier is obtainable and machine-resolvable. These were fitted in SPSS by R.B. and the values the paper prints are read from that output.

- **Variance partition (Section 9).** Fitted on the **24,697 step rows** of the current corpus, in R with lme4 and ordinal, dividing the variation between the fixed part and four levels: journal, paper, protocol, and the residual within a protocol (Table S9). The September fit it replaces is recorded in Table S15.
- **Field differences (Section 5).** A design-based test of whether the fully reproducible share differs between fields, Wald $F = 19.14$ on 2 and 1161 degrees of freedom.

##### The SPSS check

The analysis was recomputed independently in **SPSS 31** by R.B. and compared with our files quantity by quantity: **44 estimates extracted**, **28 per-field and per-technique cells compared**, every per-field difference zero to four decimals. The largest difference, 3.3336, falls on an all-fields row, where SPSS reports the population-weighted total and our files report the field-balanced mean; that is the estimand difference described above and not a disagreement. Table S14 lists all 28 compared cells and the 6 pooled estimates beside them. The syntax and the output file are in the deposit.

**Software**

| Component | Version |
| --- | --- |
| Python | 3.10.12 |
| NumPy | 2.2.6 |
| SciPy | 1.15.3 |
| pandas | 2.3.3 |
| statsmodels | 0.15.0 |
| SPSS | 31 |
| R | lme4 and ordinal, for the variance partition |

The reading itself was done by two model versions, **710 records by one and 539 by the other**, with 110 carrying no stored model; 11 distinct prompt versions appear in the snapshot. The Use of AI section gives the full account.

##### The number register

Every printed number has a register row naming its source file, selection and transformation; every superseded number is kept, with the reason and, where the number was corrected rather than removed, the row that replaced it, in the withdrawn register deposited with the data. A row gives the number as printed, where it appears, the file it came from, the selector within that file, the transformation applied, the script that emitted it and the hash of the source at the time.

A checker runs over the register and will not pass unless: every location is unique, so no two numbers claim the same place; every named deliverable exists; every `source_file` resolves; and **every printed value re-formats from its own stored raw value under its own transformation**, which is what stops a figure drifting from the number behind it.

Numbers that were printed and later superseded are not deleted. They move to the withdrawn register, each with the reason it was withdrawn and the row that replaced it.

### Supplementary tables

#### Models, versions, dates and prompt versions

The reading and re-reading were done by large language models under prompt versions that changed during the work. The counts below are taken from the run records themselves, and the mixture is stated rather than a single version.

| Activity | Model, by records | Prompt versions | Run dates | Records |
| --- | --- | --- | --- | --- |
| Reading, the 1,200 papers the reported figures rest on | claude-opus-5 689; claude-opus-5-5 401; unrecorded 110 | 10 versions (5, 6, 7, 8, 10, 11, 13, 14, 15, 16) | 2026-09-15 to 2026-09-26 | 1,200 |
| Reading, all records in the reading snapshot | claude-opus-5 710; claude-opus-5-5 539; unrecorded 110 | 11 versions (3, 5, 6, 7, 8, 10, 11, 13, 14, 15, 16) | 2026-09-15 to 2026-09-26 | 1,359 |
| Re-reading | claude-opus-5 142; claude-opus-5-5 43 | 2 versions (15, 16) | 2026-11-16 to 2026-11-24 | 185 |
| Bridge | claude-opus-5 80; claude-opus-5-5 76 | 2 versions (15, 16) | not carried in the bridge records | 156 |
| Code and drafting | model versions not recorded | not recorded | not recorded | - |
| Journal lists | Google AI Mode; Claude Sonnet 5 | not applicable | not recorded | on A.B.’s statement |

110 reading records carry neither a model nor a run date, and all 110 fall inside the 1,200 papers the reported figures rest on. They are counted as unrecorded above and are stated as such in the Methods. The bridge records carry the model and prompt version but no run date. No run record names the model used for writing code or drafting, so that row records it as unrecorded. The reading snapshot holds one record more than the number of papers read, 1,359 against 1,358: the extra is the single unclassified record, and the row above counts records, not papers.

#### Limits of the blind comparison

1. The antibodies were sampled from the model’s own list, so an antibody the model never found could not enter the comparison. The “antibody missing” row measures each side against that list, not against the paper.
2. The two did different tasks. The human coded a pre-selected list of antibodies from the paper, while the model extracted every antibody and was then filtered to the list.

3. One adjudicator, working under a procedural seal: the keys were held in a folder the adjudicator did not open.
4. The denominators come from the pairing step. An independent recomputation reproduced every count, rate and interval, but not the pairing behind 207 and 240.

**Table S1.** Journals, sample sizes, weights, policy coding and STAR or KRT

| Journal | Field(s) | Sampling cells | Papers | Weight range | Policy items | STAR | KRT |
| --- | --- | --- | --- | --- | --- | --- | --- |
| Nature Communications | cancer+immunology+neuroscience | 4 | 209 | 22.3 to 93.9 | 4 of 10 | 0 | 1 |
| Frontiers in Immunology | immunology | 2 | 88 | 146.6 to 157.8 | 0 of 10 | 0 | 0 |
| PNAS | cancer+immunology+neuroscience | 4 | 73 | 22.1 to 93.9 | 1 of 10 | 0 | 2 |
| Journal of Experimental & Clinical Cancer Research | cancer | 2 | 52 | 22.3 to 22.6 | 2 of 10 | 0 | 0 |
| Journal for ImmunoTherapy of Cancer | immunology | 2 | 50 | 33.2 to 34.6 | 1 of 10 | 0 | 0 |
| Science Advances | cancer+immunology+neuroscience | 4 | 49 | 22.3 to 93.9 | 3 of 10 | 1 | 1 |
| eLife | cancer+immunology+neuroscience | 4 | 48 | 22.3 to 93.9 | 1 of 10 | 0 | 24 |
| Journal of Experimental Medicine | immunology | 2 | 43 | 16.6 to 16.8 | 2 of 10 | 0 | 0 |
| Journal of Neuroinflammation | neuroscience | 2 | 39 | 28.6 to 30.6 | 0 of 10 | 0 | 0 |
| Neuron | neuroscience | 2 | 36 | 13.5 to 13.6 | 2 of 10 | 35 | 34 |
| Acta Neuropathologica Communications | neuroscience | 2 | 27 | 28.6 to 30.6 | 1 of 10 | 0 | 0 |
| Oncogene | cancer | 2 | 27 | 22.0 to 22.4 | 4 of 10 | 0 | 0 |
| Cell Reports | Neuroscience+ cancer | 4 | 26 | 22.3 to 66.5 | 2 of 10 | 25 | 26 |
| Brain | neuroscience | 2 | 22 | 13.5 to 13.6 | 2 of 10 | 0 | 0 |

| Journal | Field(s) | Sampling cells | Papers | Weight range | Policy items | STAR | KRT |
| --- | --- | --- | --- | --- | --- | --- | --- |
| Journal of Neuroscience | neuroscience | 2 | 19 | 13.5 to 13.6 | 0 of 10 | 0 | 0 |
| Clinical and Experimental Immunology | immunology | 2 | 18 | 6.5 to 7.3 | 0 of 10 | 0 | 0 |
| European Journal of Immunology | immunology | 2 | 18 | 16.6 to 16.8 | 2 of 10 | 0 | 0 |
| Molecular Cancer | cancer | 2 | 18 | 22.3 to 22.6 | 2 of 10 | 0 | 0 |
| Molecular Psychiatry | neuroscience | 2 | 18 | 43.9 to 46.6 | 1 of 10 | 0 | 1 |
| Nature Neuroscience | neuroscience | 2 | 17 | 13.5 to 13.6 | 4 of 10 | 0 | 0 |
| Cancer Research | cancer | 2 | 15 | 22.0 to 22.4 | 4 of 10 | 0 | 0 |
| Molecular Brain | neuroscience | 2 | 15 | 28.6 to 30.6 | 1 of 10 | 0 | 0 |
| Molecular Cancer Therapeutics | cancer | 2 | 15 | 22.0 to 22.4 | 4 of 10 | 0 | 0 |
| Allergy | immunology | 2 | 14 | 6.5 to 7.3 | 1 of 10 | 0 | 0 |
| Frontiers in Cellular Neuroscience | neuroscience | 2 | 14 | 72.6 to 74.4 | 0 of 10 | 0 | 0 |
| Nature Immunology | immunology | 2 | 14 | 16.6 to 16.8 | 5 of 10 | 0 | 0 |
| Frontiers in Aging Neuroscience | neuroscience | 2 | 11 | 72.6 to 74.4 | 0 of 10 | 0 | 1 |
| Immunity | immunology | 2 | 11 | 16.6 to 16.8 | 2 of 10 | 11 | 11 |
| ImmunoHorizons | immunology | 2 | 11 | 16.6 to 16.8 | 1 of 10 | 0 | 0 |
| Blood | immunology | 2 | 10 | 33.2 to 34.6 | 0 of 10 | 0 | 0 |
| Cancer Discovery | cancer | 2 | 10 | 22.0 to 22.4 | 4 of 10 | 0 | 0 |
| Brain Pathology | neuroscience | 2 | 9 | 24.4 to 26.1 | 0 of 10 | 0 | 0 |
| Frontiers in Molecular | neuroscience | 1 | 9 | 72.6 to | 0 of 10 | 0 | 0 |

| Journal | Field(s) | Sampling cells | Papers | Weight range | Policy items | STAR | KRT |
|---|---|---|---|---|---|---|---|
| Neuroscience | | | | 72.6 | | | |
| Frontiers in Neuroscience | neuroscience | 2 | 9 | 72.6 to 74.4 | 0 of 10 | 0 | 0 |
| Glia | neuroscience | 2 | 9 | 28.6 to 30.6 | 0 of 10 | 0 | 0 |
| Molecular Neurodegeneration | neuroscience | 2 | 9 | 28.6 to 30.6 | 0 of 10 | 0 | 0 |
| Neurobiology of Disease | neuroscience | 2 | 9 | 28.6 to 30.6 | 0 of 10 | 0 | 0 |
| Alzheimer’s & Dementia | neuroscience | 1 | 8 | 26.1 to 26.1 | 0 of 10 | 1 | 0 |
| Cancer Immunology Research | cancer | 2 | 8 | 22.0 to 22.4 | 4 of 10 | 0 | 0 |
| Journal of Immunology | immunology | 2 | 8 | 16.6 to 16.8 | 0 of 10 | 0 | 0 |
| Mucosal Immunology | immunology | 2 | 8 | 16.6 to 16.8 | 0 of 10 | 0 | 1 |
| Journal of Allergy and Clinical Immunology | immunology | 2 | 7 | 6.5 to 7.3 | 0 of 10 | 0 | 0 |
| Science Immunology | immunology | 2 | 7 | 16.6 to 16.8 | 0 of 10 | 0 | 0 |
| Acta Neuropathologica | neuroscience | 2 | 6 | 24.4 to 26.1 | 0 of 10 | 0 | 0 |
| Cellular and Molecular Immunology | immunology | 2 | 6 | 16.6 to 16.8 | 0 of 10 | 0 | 0 |
| Fluids and Barriers of the CNS | neuroscience | 2 | 5 | 28.6 to 30.6 | 1 of 10 | 0 | 0 |
| Nature | cancer+immunology | 4 | 5 | 22.1 to 93.9 | 4 of 10 | 0 | 0 |
| Nature Cancer | cancer | 2 | 5 | 22.0 to 22.4 | 0 of 10 | 0 | 0 |
| Translational Psychiatry | neuroscience | 2 | 5 | 43.9 to 46.6 | 2 of 10 | 0 | 0 |
| EMBO Journal | cancer | 2 | 4 | 22.1 to 23.1 | 0 of 10 | 0 | 0 |
| Immunology | immunology | 2 | 4 | 16.6 to | 0 of 10 | 0 | 0 |

| Journal | Field(s) | Sampling cells | Papers | Weight range | Policy items | STAR | KRT |
| --- | --- | --- | --- | --- | --- | --- | --- |
| | | | | 16.8 | | | |
| Journal of Autoimmunity | immunology | 2 | 4 | 6.5 to 7.3 | 0 of 10 | 0 | 0 |
| Journal of Neurochemistry | neuroscience | 2 | 4 | 28.6 to 30.6 | 4 of 10 | 0 | 0 |
| Neuropsychopharmacology | neuroscience | 2 | 4 | 43.9 to 46.6 | 0 of 10 | 0 | 0 |
| PLoS Biology | cancer | 2 | 3 | 22.3 to 22.6 | 0 of 10 | 0 | 0 |
| Annals of Neurology | neuroscience | 2 | 2 | 24.4 to 26.1 | 0 of 10 | 0 | 0 |
| Cancer Cell | cancer | 1 | 2 | 22.0 to 22.0 | 0 of 10 | 2 | 2 |
| Cell | immunology | 2 | 2 | 92.8 to 93.9 | 0 of 10 | 2 | 2 |
| Biological Psychiatry | neuroscience | 1 | 1 | 43.9 to 43.9 | 0 of 10 | 0 | 1 |
| Cancer Letters | cancer | 1 | 1 | 22.4 to 22.4 | 0 of 10 | 0 | 0 |

*Note.* All 60 journals, with the 1,200 qualifying papers they contributed. There is no frame-size column: per-journal frame sizes exist only for neuroscience, so frame sizes are given by stratum in S-M1 instead.

**Weight range** is the span of sampling weights in the journal; **Policy items** is how many of the required policy items the journal states.

**Table S2.** Paper-level measures, under both completeness rules

| Measure | Rule | Cancer | Immunology | Neuroscience | All fields |
| --- | --- | --- | --- | --- | --- |
| **Identifies every primary** | no rule variant | 50.8 [45.8 to 55.6] | 30.0 [24.2 to 36.1] | 42.8 [37.4 to 48.5] | 41.2 [38.1 to 44.4] |
| **All protocols complete** | Essential-steps rule | 3.5 [1.8 to 5.5] | 9.2 [5.8 to 13.2] | 27.4 [22.6 to 32.2] | 13.4 [11.3 to 15.5] |
| | Essential-steps rule, washes specified | 2.0 [0.8 to 3.5] | 6.1 [3.3 to 9.4] | 22.6 [17.8 to 27.2] | 10.2 [8.3 to 12.2] |
| | Essential-steps rule, washes not required | 6.5 [4.3 to 9.0] | 13.4 [9.2 to 17.9] | 32.6 [27.2 to 37.7] | 17.5 [15.2 to 19.9] |
| | All-steps rule | 2.5 [1.2 to 4.0] | 2.3 [0.7 to 4.4] | 7.7 [4.8 to 10.7] | 4.1 [3.0 to 5.5] |
| | All-steps rule, washes specified | 1.0 [0.2 to 2.0] | 1.6 [0.2 to 3.6] | 4.3 [2.2 to 6.7] | 2.3 [1.4 to 3.3] |
| **Fully reproducible** | Essential-steps rule | 2.5 [1.0 to 4.2] | 5.0 [2.3 to 8.1] | 16.2 [12.1 to 20.2] | 7.9 [6.1 to 9.6] |
| | Essential-steps rule, washes specified | 1.3 [0.3 to 2.5] | 3.9 [1.5 to 6.9] | 14.1 [10.3 to 18.1] | 6.4 [4.8 to 8.1] |
| | Essential-steps rule, washes not required | 4.5 [2.5 to 6.6] | 6.8 [3.7 to 10.5] | 18.1 [13.9 to 22.2] | 9.8 [7.9 to 11.8] |
| | All-steps rule | 2.0 [0.8 to 3.5] | 1.6 [0.2 to 3.6] | 3.2 [1.4 to 5.4] | 2.3 [1.4 to 3.4] |
| | All-steps rule, washes specified | 1.0 [0.2 to 2.0] | 1.5 [0.1 to 3.5] | 1.8 [0.4 to 3.5] | 1.4 [0.7 to 2.3] |

*Note.* Every paper-level measure the paper reports, for each field and for the field-balanced mean, with its 95 per cent percentile interval. Intervals are bootstrap, 2,000 replicates, seed 20261204, resampled within the 28 (field, sampling cell) strata. n is 400 papers a field and 1,200 in all, and the denominator for the identification and reproducibility measures is the 1,190 papers that can be scored, as Table S8 explains. The variants are not alternative results. The essential-steps and all-steps rules differ in what an unmentioned step means; the wash variants differ in whether a wash must be specified, merely mentioned, or is not required at all. The paper’s headline figures are the essential-steps rule rows, and the spread down each column shows how much the choice of rule matters.

All figures are percentages of papers. Reading down the two headline rows: the identification measure does not depend on the completeness rule at all, which is why it has a single row, and the reproducibility measure inherits the rule’s effect in full, because a paper is fully reproducible only if it both identifies every primary and has complete protocols.

**Panel B.** Identification at the antibody level

Table S2 counts papers. This panel counts primary antibodies, excluding the 179 made in-house, for which no catalogue entry can exist. The two measures are not interchangeable: an identifier a reader can obtain is not the same as one a machine can resolve.

| Measure | Cancer | Immunology | Neuroscience | Field-balanced |
| --- | --- | --- | --- | --- |
| Identifier obtainable | 83.2 [79.5 to 86.8] | 53.6 [46.9 to 60.8] | 70.0 [64.3 to 75.4] | 69.0 [65.6 to 72.2] |
| Machine-resolvable (RRID) | 14.4 [10.2 to 19.1] | 11.3 [6.7 to 16.3] | 14.1 [10.0 to 18.4] | 13.3 [10.8 to 16.0] |

A supplier with a catalogue number makes an antibody obtainable; only an RRID makes it resolvable without a human reading the sentence.

**Panel C.** Identification against completeness, paper by paper

The 1,190 papers that can be scored, cross-classified. Percentages are unweighted shares of those 1,190 and sum to 100; counts are in brackets.

| | Every protocol complete | At least one incomplete |
| --- | --- | --- |
| Identifies every primary | 7.9 [6.2 to 9.7] (92) | 33.3 [30.3 to 36.2] (389) |
| Does not identify every primary | 5.3 [4.0 to 6.9] (61) | 53.5 [50.3 to 56.6] (648) |

Of the 481 papers that identify every primary, 80.2 [75.7 to 84.4] still leave a protocol incomplete. Identifying the antibody and describing what was done with it are close to independent.

**Table S3.** Protocol completeness by technique, under both rules

| Technique | Rule | Complete | 95% interval | n |
| --- | --- | --- | --- | --- |
| WB | Essential-steps rule | 20.8% | 17.1 to 24.8 | 715 |
| WB | All-steps rule | 30.1% | 25.8 to 34.6 | 715 |
| IHC | Essential-steps rule | 23.3% | 18.8 to 28.1 | 780 |
| IHC | All-steps rule | 3.4% | 1.4 to 6.1 | 780 |
| IF | Essential-steps rule | 35.7% | 30.5 to 40.9 | 800 |
| IF | All-steps rule | 19.9% | 16.0 to 24.0 | 800 |
| ICC | Essential-steps rule | 45.3% | 32.0 to 59.3 | 108 |
| ICC | All-steps rule | 41.3% | 28.4 to 54.7 | 108 |
| FACS | Essential-steps rule | 26.6% | 22.2 to 31.1 | 1,246 |
| FACS | All-steps rule | 3.2% | 1.7 to 4.9 | 1,246 |
| histology | Essential-steps rule | 30.7% | 27.1 to 34.2 | 1,688 |
| histology | All-steps rule | 13.7% | 11.3 to 16.3 | 1,688 |

*Note.* Protocol-level completeness, every technique, under each of the two rules the paper reports. Intervals are percentile bootstrap, 2,000 replicates, seed 20261204, resampled within the 28 (field, sampling cell) strata. n is protocols.

The two rules differ in what a silent protocol is taken to mean: the essential-steps rule counts a step as met when the paper does not mention it, the all-steps rule requires it to be specified. Table S5 shows how much of the essential-steps rule’s completeness rests on that silence.

**Table S4.** Each protocol step, by technique

| Technique | Step | Specified | Named only | Not mentioned | By silence | n |
| --- | --- | --- | --- | --- | --- | --- |
| WB | blocking | 54.7% | 2.1% | 43.2% | 0.0% | 715 |
| WB | detection | 70.9% | 11.5% | 17.6% | 0.0% | 715 |
| WB | primary incubation | 53.7% | 27.4% | 18.9% | 0.0% | 715 |
| WB | secondary incubation | 44.0% | 27.2% | 28.8% | 0.0% | 706 |
| WB | washes | 25.9% | 7.4% | 66.7% | 0.0% | 715 |
| IHC | blocking | 47.4% | 4.1% | 48.5% | 0.0% | 780 |
| IHC | detection | 71.5% | 8.5% | 20.0% | 0.0% | 780 |
| IHC | fixation | 72.7% | 2.2% | 25.1% | 0.0% | 780 |
| IHC | permeabilization | 30.4% | 0.1% | 69.5% | 69.5% | 744 |
| IHC | primary incubation | 59.4% | 23.1% | 17.6% | 0.0% | 780 |
| IHC | retrieval | 39.5% | 3.5% | 57.0% | 39.1% | 780 |
| IHC | secondary incubation | 43.6% | 24.2% | 32.2% | 0.0% | 768 |
| IHC | section thickness | 55.4% | 0.0% | 44.6% | 44.6% | 780 |
| IHC | washes | 32.7% | 8.0% | 59.4% | 0.0% | 780 |
| IF | blocking | 67.4% | 3.2% | 29.4% | 0.0% | 800 |
| IF | detection | 90.1% | 2.8% | 7.1% | 0.0% | 800 |
| IF | fixation | 81.6% | 2.8% | 15.6% | 0.0% | 800 |
| IF | permeabilization | 56.1% | 1.3% | 42.6% | 42.6% | 782 |
| IF | primary incubation | 75.0% | 18.0% | 7.0% | 0.0% | 800 |
| IF | retrieval | 29.1% | 2.8% | 68.1% | 56.3% | 426 |
| IF | secondary incubation | 62.6% | 22.5% | 14.9% | 0.4% | 770 |
| IF | section thickness | 60.8% | 0.0% | 39.2% | 39.2% | 426 |
| IF | washes | 50.6% | 11.5% | 37.9% | 0.0% | 800 |

| Technique | Step | Specified | Named only | Not mentioned | By silence | n |
|---|---|---|---|---|---|---|
| ICC | blocking | 63.0% | 2.8% | 34.3% | 0.0% | 108 |
| ICC | detection | 88.0% | 2.8% | 9.3% | 0.0% | 108 |
| ICC | fixation | 82.4% | 5.6% | 12.0% | 0.0% | 108 |
| ICC | permeabilization | 62.0% | 2.8% | 35.2% | 35.2% | 108 |
| ICC | primary incubation | 71.3% | 16.7% | 12.0% | 0.0% | 108 |
| ICC | secondary incubation | 54.8% | 24.0% | 21.1% | 0.0% | 104 |
| ICC | washes | 50.9% | 12.0% | 37.0% | 0.0% | 108 |
| FACS | blocking | 31.8% | 6.5% | 61.7% | 61.7% | 1,246 |
| FACS | fixation | 40.5% | 3.9% | 55.7% | 55.7% | 1,246 |
| FACS | permeabilization | 36.1% | 4.2% | 59.7% | 59.7% | 1,170 |
| FACS | primary incubation | 53.0% | 36.8% | 10.2% | 0.0% | 1,246 |
| FACS | secondary incubation | 10.0% | 10.2% | 79.7% | 55.6% | 849 |
| FACS | washes | 31.9% | 23.4% | 44.7% | 0.0% | 1,246 |

*Note.* Every step the scoring considers, for every technique, with the share of protocols that specify it, the share that name it without its parameters, and the share that do not mention it. The final column is the share passing only because the step was not mentioned, which is the quantity Table S5 summarises. n is protocols and the percentages are unweighted within the technique.

**By silence** is the share passing only because the step is never mentioned, which the essential-steps rule does not count against a protocol.

**Table S5.** Completeness that rests only on a step not being mentioned

| Group | Complete, essential-steps | Of those, by silence | Share | |
|---|---|---|---|---|
| FACS | 347 | 312 | 89.9% | |
| ICC | 43 | 4 | 9.3% | |
| IF | 273 | 132 | 48.4% | |
| IHC | 168 | 145 | 86.3% | |
| WB | 155 | 0 | 0.0% | |
| histology | 484 | 281 | 58.1% | |
| IF retrieval | 426 | 54 | 12.7% | exempt via missing/unspecified prep; 49 of those also silent on retrieval |
| IHC retrieval | 780 | 136 | 17.4% | exempt via missing/unspecified prep; 113 of those also silent on retrieval |

*Note.* Of the protocols the essential-steps rule counts complete, the share that are complete only because a step was not mentioned rather than because it was specified.

**Of those, by silence** is the share of the complete protocols that are complete only because a step is unmentioned.

The IHC retrieval row is the one the Results section singles out: 136 of 780 protocols are exempt from antigen retrieval only because the preparation was not stated, so the exemption is a consequence of silence rather than of a stated method.

**Table S6.** Journal requirements: every model in Section 8

| Model | Odds ratio | 95% interval |
|---|---|---|
| identification, paper level | 1.67 | [1.18 to 2.35] |
| identification, antibody level | 3.48 | [2.31 to 5.26] |
| validation, antibody level | 12.92 | [7.49 to 22.28] |
| identifier obtainable | 3.40 | [2.22 to 5.22] |
| identifier machine-resolvable | 5.12 | [2.72 to 9.67] |

*Note.* Odds ratios for the journal’s own rule, required against states none. The journals that only encourage are reported apart and are in neither group.

**The encouraged-only journals, reported apart.** Weighted share with a resolving identifier: 72.0% at antibody level over 618 rows, and 43.8% at paper level over 48 papers. For comparison the required group is 80.3 per cent and the states-none group 50.0 per cent at antibody level, so the encouraged journals sit between the two.

Validation has no encouraged group: the journals’ validation rules are required or none.

**Table S7.** Key Resources Table and STAR Methods, four groups

| Group | Papers |
| --- | --- |
| Key Resources Table and STAR Methods both | 73 |
| Key Resources Table only | 34 |
| STAR Methods only | 4 |
| Neither | 1,089 |

*Note.* Every paper falls into exactly one of four groups, and the four sum to the 1,200 papers.

The concentration in one journal is worth stating plainly: eLife contributes 24 of the 107 papers carrying a Key Resources Table, and **all 24 of those eLife papers carry the table without STAR Methods**, out of 48 eLife papers in the corpus. The Key Resources Table is therefore close to a single journal’s house format in this corpus rather than a field-wide practice, and Section 7 should not be read as evidence of broad adoption.

**Table S8.** Reporting by journal group and by journal

| Group | Journals | Papers | Identifies every primary, n (%) | Fully reproducible, n (%) |
| --- | --- | --- | --- | --- |
| Requires identification | 15 | 488 | 237 (48.6%) | 41 (8.4%) |
| Encourages identification | 1 | 48 | 23 (47.9%) | 4 (8.3%) |
| Mentions it, does not require it | 5 | 128 | 40 (31.2%) | 12 (9.4%) |
| No identification policy found | 26 | 466 | 164 (35.2%) | 33 (7.1%) |
| Policy not coded | 13 | 60 | 17 (28.3%) | 2 (3.3%) |

*Note.* 1,190 of the 1,200 qualifying papers can be scored. The other 10 are outside this table for two reasons it records separately: 10 have no primary antibody, so the identification measure has no denominator, and 0 have protocols none of whose steps are scorable, so there is nothing to score. Both are scoring rules, and they are the reason the paper-level denominator is 1,190 rather than 1,200. Journals are grouped by their antibody-identification policy, the variable the Section 8 models use, and are listed **alphabetically within each group: this table is not a ranking** and should not be read as one. Every percentage here is an unweighted count within the group or the journal, not a population estimate; the weighted estimates are in Table 3 and the models in Table S6. Most journals contribute about twenty papers, so a single-journal percentage moves by roughly five points per paper and the n column should be read first.

Both measure columns are counts of papers with the percentage of the group or journal in brackets.

**By journal**

| Journal | Group | Papers | Papers identifying every primary, n | Papers fully reproducible, n |
| --- | --- | --- | --- | --- |
| Cancer Discovery | Requires identification | 10 | 4 of 10 | 2 of 10 |
| Cancer Immunology Research | Requires identification | 8 | 5 of 8 | 0 of 8 |
| Cancer Research | Requires identification | 15 | 7 of 15 | 0 of 15 |
| Cell Reports | Requires identification | 26 | 18 of 26 | 4 of 26 |
| Immunity | Requires identification | 11 | 5 of 11 | 0 of 11 |
| Journal of Experimental Medicine | Requires identification | 43 | 12 of 43 | 1 of 43 |
| Journal of Neurochemistry | Requires identification | 4 | 0 of 4 | 0 of 4 |
| Molecular Cancer Therapeutics | Requires identification | 15 | 1 of 15 | 0 of 15 |
| Nature | Requires identification | 5 | 2 of 5 | 0 of 5 |
| Nature Communications | Requires identification | 208 | 113 of 208 | 14 of 208 |
| Nature Immunology | Requires identification | 14 | 7 of 14 | 1 of 14 |
| Nature Neuroscience | Requires identification | 17 | 11 of 17 | 4 of 17 |
| Neuron | Requires identification | 36 | 16 of 36 | 11 of 36 |
| Oncogene | Requires identification | 27 | 19 of 27 | 1 of 27 |
| Science Advances | Requires identification | 49 | 17 of 49 | 3 of 49 |
| eLife | Encourages identification | 48 | 23 of 48 | 4 of 48 |

| Journal | Group | Papers | Papers identifying every primary, n | Papers fully reproducible, n |
|---|---|---|---|---|
| Frontiers in Aging Neuroscience | Mentions it, does not require it | 11 | 5 of 11 | 1 of 11 |
| Frontiers in Cellular Neuroscience | Mentions it, does not require it | 14 | 5 of 14 | 1 of 14 |
| Frontiers in Immunology | Mentions it, does not require it | 85 | 22 of 85 | 5 of 85 |
| Frontiers in Molecular Neuroscience | Mentions it, does not require it | 9 | 2 of 9 | 1 of 9 |
| Frontiers in Neuroscience | Mentions it, does not require it | 9 | 6 of 9 | 4 of 9 |
| Acta Neuropathologica | No identification policy found | 6 | 1 of 6 | 0 of 6 |
| Acta Neuropathologica Communications | No identification policy found | 27 | 9 of 27 | 2 of 27 |
| Allergy | No identification policy found | 14 | 5 of 14 | 1 of 14 |
| Alzheimer’s & Dementia | No identification policy found | 8 | 4 of 8 | 0 of 8 |
| Annals of Neurology | No identification policy found | 2 | 0 of 2 | 0 of 2 |
| Biological Psychiatry | No identification policy found | 1 | 0 of 1 | 0 of 1 |
| Blood | No identification policy found | 10 | 1 of 10 | 0 of 10 |
| Brain | No identification | 22 | 9 of 22 | 3 of 22 |

| Journal | Group | Papers | Papers identifying every primary, n | Papers fully reproducible, n |
| --- | --- | --- | --- | --- |
| | policy found | | | |
| Brain Pathology | No identification policy found | 9 | 2 of 9 | 1 of 9 |
| Clinical and Experimental Immunology | No identification policy found | 18 | 3 of 18 | 0 of 18 |
| European Journal of Immunology | No identification policy found | 17 | 5 of 17 | 1 of 17 |
| Fluids and Barriers of the CNS | No identification policy found | 5 | 1 of 5 | 0 of 5 |
| Glia | No identification policy found | 9 | 7 of 9 | 5 of 9 |
| ImmunoHorizons | No identification policy found | 10 | 1 of 10 | 0 of 10 |
| Journal for ImmunoTherapy of Cancer | No identification policy found | 48 | 7 of 48 | 0 of 48 |
| Journal of Experimental & Clinical Cancer Research | No identification policy found | 52 | 24 of 52 | 0 of 52 |
| Journal of Neuroinflammation | No identification policy found | 39 | 12 of 39 | 2 of 39 |
| Journal of Neuroscience | No identification policy found | 19 | 9 of 19 | 5 of 19 |
| Molecular Brain | No identification policy found | 15 | 6 of 15 | 2 of 15 |
| Molecular Cancer | No identification policy found | 17 | 7 of 17 | 0 of 17 |

| Journal | Group | Papers | Papers identifying every primary, n | Papers fully reproducible, n |
| --- | --- | --- | --- | --- |
| Molecular Neurodegeneration | No identification policy found | 9 | 3 of 9 | 0 of 9 |
| Molecular Psychiatry | No identification policy found | 18 | 9 of 18 | 4 of 18 |
| Neurobiology of Disease | No identification policy found | 9 | 5 of 9 | 2 of 9 |
| Neuropsychopharmacology | No identification policy found | 4 | 4 of 4 | 1 of 4 |
| PNAS | No identification policy found | 73 | 27 of 73 | 3 of 73 |
| Translational Psychiatry | No identification policy found | 5 | 3 of 5 | 1 of 5 |
| Cancer Cell | Policy not coded | 2 | 2 of 2 | 0 of 2 |
| Cancer Letters | Policy not coded | 1 | 0 of 1 | 0 of 1 |
| Cell | Policy not coded | 2 | 1 of 2 | 0 of 2 |
| Cellular and Molecular Immunology | Policy not coded | 6 | 2 of 6 | 0 of 6 |
| EMBO Journal | Policy not coded | 4 | 3 of 4 | 0 of 4 |
| Immunology | Policy not coded | 4 | 1 of 4 | 0 of 4 |
| Journal of Allergy and Clinical Immunology | Policy not coded | 7 | 2 of 7 | 1 of 7 |
| Journal of Autoimmunity | Policy not coded | 4 | 0 of 4 | 0 of 4 |
| Journal of Immunology | Policy not coded | 8 | 0 of 8 | 0 of 8 |

| Journal | Group | Papers | Papers identifying every primary, n | Papers fully reproducible, n |
| --- | --- | --- | --- | --- |
| Mucosal Immunology | Policy not coded | 7 | 1 of 7 | 0 of 7 |
| Nature Cancer | Policy not coded | 5 | 3 of 5 | 0 of 5 |
| PLoS Biology | Policy not coded | 3 | 0 of 3 | 0 of 3 |
| Science Immunology | Policy not coded | 7 | 2 of 7 | 1 of 7 |

Counts rather than percentages in the per-journal panel, deliberately: at these denominators a percentage invites a comparison the data cannot carry.

**Table S9.** Variance partition, latent-scale shares (per cent)

| Model | Fixed | Journal | Paper | Protocol | Steps | ICC jrnl | ICC paper | ICC prot | Fit |
| --- | --- | --- | --- | --- | --- | --- | --- | --- | --- |
| **Steps described** | | | | | | | | | |
| M0, no fixed effects | 0.0 | 3.8 | 17.4 | 12.5 | 66.3 | 3.8 | 21.2 | 33.7 | AIC 29905 |
| M1, step | 17.5 | 3.6 | 18.4 | 15.7 | 44.9 | 4.3 | 26.6 | 45.6 | AIC 26159 |
| M2, step and technique | 22.0 | 1.6 | 18.6 | 12.5 | 45.3 | 2.1 | 25.9 | 41.9 | AIC 25804 |
| M3, step, technique and field | 24.5 | 0.0 | 18.1 | 12.3 | 45.0 | 0.0 | 24.0 | 40.4 | AIC 25753 |
| M4, step, technique, field and sampling cell | 22.2 | 0.0 | 17.9 | 12.6 | 47.3 | 0.0 | 23.0 | 39.1 | AIC 25791 |
| **Steps specified** | | | | | | | | | |
| M0, no fixed effects | 0.0 | 5.7 | 19.8 | 15.1 | 59.4 | 5.7 | 25.5 | 40.6 | AIC 30197 |
| M1, step | 9.3 | 5.3 | 20.6 | 17.0 | 47.7 | 5.9 | 28.6 | 47.3 | AIC 27884 |
| M2, step and technique | 15.0 | 2.4 | 20.2 | 13.6 | 48.7 | 2.9 | 26.7 | 42.7 | AIC 27484 |
| M3, step, technique | 19.3 | 0.0 | 19.3 | 13.4 | 48.0 | 0.0 | 23.9 | 40.5 | AIC 27413 |

| Model | Fixed | Journal | Paper | Protocol | Steps | ICC jrnl | ICC paper | ICC prot | Fit |
|---|---|---|---|---|---|---|---|---|---|
| and field | | | | | | | | | |
| M4, step, technique, field and sampling cell | 17.6 | 0.0 | 18.7 | 13.7 | 50.0 | 0.0 | 22.7 | 39.3 | AIC 27431 |
| **Ordinal (not stated < named only < specified)** | | | | | | | | | |
| O0, no fixed effects | 0.0 | 4.7 | 17.6 | 14.6 | 63.0 | NA | NA | NA | logLik -21501 |
| O3, step, technique and field | 19.6 | 0.0 | 17.8 | 13.4 | 49.2 | NA | NA | NA | logLik -19729 |

*Note.* The 24,697-step refit, replacing September’s fit. Random intercepts for journal, paper within journal and protocol within paper; logistic residual pi^2/3.

Columns are shares of latent-scale variance: **Fixed**, the fixed effects; **Journal**; **Paper**, within journal; **Protocol**, within paper; **Steps**, between steps within a protocol. **ICC jrnl**, **ICC paper** and **ICC prot** are intraclass correlations at those three levels. **Fit** is the Akaike information criterion (AIC), for which a lower value is the better fit; the two ordinal models give a log-likelihood instead, which is not comparable with an AIC. M4 is fitted with nAGQ = 0.

**Table S10.** Robustness: every estimator of protocol steps specified

| Estimator | Cancer | Immunology | Neuroscience | All fields |
|---|---|---|---|---|
| Per paper, inherited evidence | 44.8 | 39.7 | 62.9 | 49.1 |
| Per paper, own evidence only | 38.4 | 35.4 | 56.6 | 43.5 |
| Per protocol, own evidence only | 38.9 | 34.5 | 53.1 | 42.2 |
| Pooled slots, inherited evidence | 47.8 | 41.7 | 64.8 | 51.5 |
| Pooled slots, own evidence only | 38.9 | 35.5 | 54.0 | 42.8 |
| **Span, lowest to highest** | 38.4 to 47.8 | 34.5 to 41.7 | 53.1 to 64.8 | 42.2 to 51.5 |

*Note.* The five estimators behind Figure S1, in full. Each pairs a unit of analysis with an evidence rule. Per protocol with inherited evidence is not estimated, so there are five rather than six. The final row is the span between the lowest and the highest estimator for that field, which is the whole of the sensitivity to this choice.

All figures are percentages of protocol steps specified. The ordering of the fields is the same under every estimator.

**Table S10, panel B.** Hand-check of the buffer rules

The buffer rules were applied by the scoring code and then checked by hand on a drawn sample of protocols, to establish that the rule had been applied as written rather than merely applied. Every protocol checked was ruled correct, so the figures below are exact 95 per cent lower bounds from a sample with no observed failures; with no failures the upper bound is always 100 per cent and carries no information.

| Rule checked | Correct | Checked | Exact 95% lower bound |
| --- | --- | --- | --- |
| Both rules together | 20 | 20 | 83.2% |
| Permeabilisation | 8 | 8 | 63.1% |
| Blocking, D5 | 12 | 12 | 73.5% |

A sample this size cannot exclude a failure rate of a few per cent, and the lower bounds say so plainly. What it does establish is that no failure was found where one would most likely appear.

**Table S11.** The re-read, by stratum

| Stratum | How chosen | n | Changed | Share | Net primaries | Net IDs | Net dilutions |
| --- | --- | --- | --- | --- | --- | --- | --- |
| Audit sample, classes A and B | random, seed 20261115, allocated by field in proportion (25 cancer, 17 immunology, 18 neuroscience), from the papers whose supplements carried no antibody or Methods content (A) or whose content the first reading already had (B) | 60 | 55 | 91.7% | +28 | +2 | -14 |
| Class C, can change | a supplementary file carrying antibody or Methods content was not already represented in the first reading, or more than two new identifiers appeared | 125 | 113 | 90.4% | +436 | +276 | +398 |
| Blind stratum | the 30 blind-coded papers, read like the rest but reported only in Section 11 | 17 | see Section 11 | | | | |

*Note.* The 202 papers listed for re-reading were three strata, assigned by a script before re-reading, over 687 candidate papers. 185 had a usable pair of readings; the 17 blind papers are scored in Section 11 and carry counts only.

**Net IDs** and **Net dilutions** are the net change in resolving identifiers and in stated dilutions across the re-read.

**Reading the table.** The audit sample is the estimate that generalises: it was drawn at random from the papers that were not selected for re-reading, so its figures bound what a re- read of the rest would find. Class C was selected precisely because its readings could change, so its figures are a bound from a sample selected on the property being measured and not an estimate of the corpus. The change rates are close in the two strata; the net movement is not.

The second reading judged 3 of the 185 compared papers not to use antibody staining at all. Those papers remain in the corpus and in every estimate.

**Table S12.** The blind comparison, in full

| Quantity | Count |
| --- | --- |
| Papers read blind by both readers | 30 |
| Frame the papers were drawn from | 240 |
| Field-by-field pairs compared | 207 |
| Pairs that disagreed and went to adjudication | 103 |
| Disagreements traced to an artefact of the extraction rather than a reading | 16 |

*Note.* Two readers worked the same papers without sight of each other’s extraction. The table is the structure of that comparison; the adjudication sheet itself is not reproduced here.

The number that matters is the third against the fourth: 103 of the 207 compared pairs needed adjudication, and 16 of those were artefacts rather than genuine differences of reading. The remaining pairs agreed without intervention.

**Panel B.** The step comparison

The same 30 papers were compared step by step: the human coder’s coding against the model’s reading, on the protocols both had. The intervals are bootstrap intervals over the 30 papers, 2,000 replicates.

| Quantity | Estimate | 95% interval |
|---|---|---|
| Step cells compared | 374 | |
| Raw agreement, three level | 0.8610 | 0.8016 to 0.9069 |
| Cohen kappa, three level | 0.7653 | 0.6617 to 0.8432 |
| Raw agreement, specified or not | 0.9064 | 0.8522 to 0.9481 |
| Cohen kappa, specified or not | 0.8124 | 0.6999 to 0.8944 |
| ICC(2,1) on the share of steps specified | 0.8737 | 0.7414 to 0.9557 |
| Completeness verdict agreement, essential-steps rule | 0.8727 | 0.7736 to 0.9616 |
| Completeness verdict agreement, all-steps rule | 0.9636 | 0.9062 to 1.0000 |

Of those cells, 46 disagreements were adjudicated. On the scoring the paper’s figures use, the adjudicator ruled for the model in 26 of them (56.5%, 41.1% to 71.1%), for the human coder in 15 (32.6%, 19.5% to 48.0%) and for neither in 5. Taken over all 374 compared cells, and counting agreements as correct, the model was wrong in 20 (5.3%, 3.3% to 8.1%) and the human coder in 31 (8.3%, 5.7% to 11.6%). Under the buffer rules (Table S10, panel B), three of the five cells where neither was right become cells where the model was right: it is then right in 29 of 46 (63.0%, 47.5% to 76.8%) and wrong in 17 of 374 (4.5%, 2.7% to 7.2%).

**Panel C.** Errors by direction

Two directions are distinguished. **False-missing** is calling a detail absent when the paper gives it, which lowers completeness. **False-present** is reporting a detail the paper does not give. A disagreement where both sides gave a value and the values differ is a wrong value, and a step placed at the wrong one of the three levels without being called absent is a level error; neither is a direction, and both are shown apart.

| Component | Side | False-missing | False-present | Other |
|---|---|---|---|---|
| Antibody fields, 103 adjudicated | model | 12 | 1 | 8 wrong values |
| Antibody fields, 103 adjudicated | human coder | 30 | 2 | 31 wrong values |
| Step cells, 46 resolved | model | 12 | 2 | 6 level errors |
| Step cells, 46 resolved | human coder | 20 | 7 | 4 level errors |

The denominators are adjudicated disagreements, not all compared pairs: cells on which the two readings agreed were never adjudicated, so these are the composition of the disputes rather than error rates over the corpus. The rates over all compared pairs are in Table 4 and in the antibody comparison at the head of this table.

**Table S13.** The batch 1 planted-error audit

| Planted item | Count |
| --- | --- |
| Papers in the effective batch | 36 |
| Antibody-table values altered | 26 |
| Antibody-table values blanked | 22 |
| Protocol-step items | 12 |
| **Planted items in all** | **60** |

*Note.* Known errors were planted in a batch of papers and the extraction was run without knowing which items carried them, to test whether the verification would surface them.

The three item types are disjoint and account for every row of the audit file, which the building script refuses to proceed without. Altering a value and blanking one test different things: an altered value should be reported as the paper states it, wrong, while a blanked one should be reported as absent, so the two together separate a transcription failure from a silent invention.

**Table S14.** SPSS against our estimates, row by row

| Quantity | Field | SPSS | Ours | Difference |
| --- | --- | --- | --- | --- |
| All protocols complete, all-steps rule | All fields | 4.0178 | 4.1400 | 0.1222 |
| All protocols complete, all-steps rule | cancer | 2.4949 | 2.4949 | 0.0000 |
| All protocols complete, all-steps rule | immunology | 2.2686 | 2.2686 | 0.0000 |
| All protocols complete, all-steps rule | neuroscience | 7.6565 | 7.6565 | 0.0000 |
| All protocols complete, essential-steps rule | All fields | 13.9589 | 13.3701 | 0.5888 |
| All protocols complete, essential-steps rule | cancer | 3.5032 | 3.5032 | 0.0000 |
| All protocols complete, essential-steps rule | immunology | 9.2336 | 9.2336 | 0.0000 |
| All protocols complete, essential-steps rule | neuroscience | 27.3735 | 27.3735 | 0.0000 |
| Fully reproducible, all-steps rule | All fields | 2.2204 | 2.2962 | 0.0758 |
| Fully reproducible, all-steps rule | cancer | 2.0075 | 2.0075 | 0.0000 |

| Quantity | Field | SPSS | Ours | Difference |
| --- | --- | --- | --- | --- |
| Fully reproducible, all-steps rule | immunology | 1.6394 | 1.6394 | 0.0000 |
| Fully reproducible, all-steps rule | neuroscience | 3.2417 | 3.2417 | 0.0000 |
| Fully reproducible, essential-steps rule | All fields | 8.1120 | 7.8760 | 0.2360 |
| Fully reproducible, essential-steps rule | cancer | 2.5089 | 2.5089 | 0.0000 |
| Fully reproducible, essential-steps rule | immunology | 4.9504 | 4.9504 | 0.0000 |
| Fully reproducible, essential-steps rule | neuroscience | 16.1688 | 16.1688 | 0.0000 |
| Identifies every primary antibody | All fields | 37.8714 | 41.2050 | 3.3336 |
| Identifies every primary antibody | cancer | 50.7854 | 50.7854 | 0.0000 |
| Identifies every primary antibody | immunology | 29.9811 | 29.9811 | 0.0000 |
| Identifies every primary antibody | neuroscience | 42.8485 | 42.8485 | 0.0000 |
| Protocol complete, all-steps rule | IHC | 3.4059 | 3.4059 | 0.0000 |
| Protocol complete, all-steps rule | WB | 30.0702 | 30.0702 | 0.0000 |
| Protocol complete, all-steps rule | ICC | 41.3391 | 41.3391 | 0.0000 |
| Protocol complete, all-steps rule | FACS | 3.2080 | 3.2080 | 0.0000 |
| Protocol complete, all-steps rule | IF | 19.8582 | 19.8582 | 0.0000 |
| Protocol complete, essential-steps rule | IHC | 23.3100 | 23.3100 | 0.0000 |
| Protocol complete, essential-steps rule | WB | 20.8039 | 20.8039 | 0.0000 |
| Protocol complete, essential-steps rule | ICC | 45.2939 | 45.2939 | 0.0000 |
| Protocol complete, essential-steps rule | FACS | 26.5865 | 26.5865 | 0.0000 |
| Protocol complete, essential-steps rule | IF | 35.6713 | 35.6713 | 0.0000 |
| Steps specified, ratio of totals | cancer | 47.8490 | 47.8493 | 0.0003 |
| Steps specified, ratio of totals | immunology | 41.7430 | 41.7430 | 0.0000 |
| Steps specified, ratio of totals | neuroscience | 64.7960 | 64.7958 | 0.0002 |
| Steps specified, ratio of totals | All fields | 49.9690 | 49.9690 | 0.0000 |

*Note.* 8 quantities across 34 rows: 28 compared cells and 6 pooled estimates. The export holds 10 pooled estimates in all; the other 4 are quantities our files do not carry. The all-fields rows differ by construction: SPSS reports the population-weighted total and our files report the field-balanced mean of the three fields, which are different estimands. Every per-field difference is zero to four decimals except where noted.

The largest difference is 3.3336, on identification of every primary for all fields, so it is the estimand difference rather than a disagreement.

##### The Section 8 models

These are a different case and the table should not be read as checking them. Their printed values are taken from R.B.’s SPSS output, which is in the deposit, so for Section 8 SPSS is the estimate rather than a check on it. All fifteen rows:

| Model | Odds ratio | 95% interval |
| --- | --- | --- |
| identification, paper level | 1.67 | [1.18 to 2.35] |
| identification, antibody level | 3.48 | [2.31 to 5.26] |
| validation, antibody level | 12.92 | [7.49 to 22.28] |
| identifier obtainable | 3.40 | [2.22 to 5.22] |
| identifier machine-resolvable | 5.12 | [2.72 to 9.67] |

**Table S15.** September’s values, and why each differs from the printed figure

| Quantity | September | Printed | Why they differ |
| --- | --- | --- | --- |
| Identification, primary set | 36.4% | 41.2% | September counted the six papers with no antibodies as successes. The printed figure is computed on the 1,190 papers that have at least one primary antibody, so a paper with nothing to identify is outside the measure rather than a success within it. Table S8 sets out both gates. |
| Flow cytometry share, cancer | 29.0% | 29.0% | September’s technique shares are unweighted protocol counts. The printed shares weight each protocol by its paper’s sampling weight. |
| Flow cytometry share, immunology | 60.4% | 54.9% | The same difference, and the largest of them: immunology’s FACS protocols sit in papers with lower weights, so weighting moves the share by more than five points. |
| Flow cytometry share, neuroscience | 8.6% | 9.0% | The same difference. |

| Quantity | September | Printed | Why they differ |
|---|---|---|---|
| Flow cytometry share, all fields | 32.7% | 31.0% | The field-balanced mean of the three, under each handling. |
| Variance partition | September fit | 24,697-step refit | September’s partition was fitted unweighted on the September scoring. The paper reports the refit on the current step corpus, in lme4 and ordinal, which is Table S9. The September fit is not printed. |
| Comparison at a common technique mix | September-scored | not used | September’s comparison was scored under the September scoring code. It is not carried forward and no version of it is printed. |

*Note.* Several quantities were first computed in September 2026, under the September scoring. This table is every one of them that differs from what the paper now prints, with the reason. **None of these is a correction of an error**: each is a different, defensible choice that was made earlier and has since been superseded by one the paper argues for.

**On prevalence and the technique shares.** September’s prevalence and technique shares were taken from the September files rather than recomputed. The screening counts the paper now reports are recomputed from the draw and screening records; Table S-M1 gives those stage by stage.

**Table S16.** Dilution stated without an amount

| Field | Dilution stated | Of those, no amount |
|---|---|---|
| cancer | 5,124 | 373 |
| immunology | 2,424 | 358 |
| neuroscience | 4,153 | 194 |

*Note.* Of the 24,794 reagent rows in the corpus, 11,701 state a dilution. In 925 of those the record carries no ratio: the paper says a dilution was used, or gives it in a native unit such as microlitres per test or micrograms per millilitre, without an amount a reader could apply. The remaining 10,776 carry a ratio.

**Of those, no amount** is the share of the dilution-stating protocols that give no amount with it.

By technique, rows stating a dilution without an amount: FACS 502, WB 135, IF 123, IHC 84, 51, ICC 30.

**Table S17.** Reporting by publication period

| Field | 2021-2023 | 2024-2025 | Change | 95% CI, change |
|---|---|---|---|---|
| Cancer | 2.3 | 2.8 | +0.5 | -2.5 to 3.7 |
| Immunology | 6.3 | 3.1 | -3.2 | -9.0 to 2.5 |
| Neuroscience | 14.1 | 19.5 | +5.4 | -3.5 to 14.1 |
| All fields | 7.6 | 8.5 | +0.9 | -2.6 to 4.4 |

*Note.* The two sampling periods compared descriptively. **This comparison was specified on 18 December 2026, after the main analysis**, and the design fixed before any period figure was computed. Period is one of the sampling strata, so no reweighting was needed: there are 708 papers in 2021-2023 and 492 in 2024-2025. Intervals are percentile bootstrap, 2,000 replicates, seed 20261204, papers resampled within the 28 (field, sampling cell) strata. **The difference is taken inside each replicate**, so the interval on it is a single interval and not the gap between two.

**Fully reproducible, essential-steps rule**

Basis: 1,190 papers; the unit is the paper.

**Steps specified**

| Field | 2021-2023 | 2024-2025 | Change | 95% CI, change |
|---|---|---|---|---|
| Cancer | 46.5 | 48.7 | +2.2 | -2.4 to 6.9 |
| Immunology | 39.3 | 42.7 | +3.5 | -2.8 to 9.9 |
| Neuroscience | 61.8 | 65.8 | +4.0 | -0.9 to 9.0 |
| All fields | 49.2 | 52.4 | +3.2 | 0.2 to 6.4 |

Basis: 3,649 protocols; the unit is the protocol.

**Primary antibodies identified**

| Field | 2021-2023 | 2024-2025 | Change | 95% CI, change |
|---|---|---|---|---|
| Cancer | 82.3 | 83.4 | +1.1 | -6.0 to 8.3 |
| Immunology | 45.5 | 65.9 | +20.4 | 6.8 to 34.0 |
| Neuroscience | 67.3 | 75.7 | +8.5 | -2.6 to 18.4 |
| All fields | 65.0 | 75.0 | +10.0 | 3.3 to 16.1 |

Basis: 20,004 primaries; the unit is the antibody.

**Primary antibodies with a resolvable RRID**

| Field | 2021-2023 | 2024-2025 | Change | 95% CI, change |
|---|---|---|---|---|
| Cancer | 13.7 | 15.1 | +1.4 | -7.1 to 10.2 |
| Immunology | 9.2 | 14.3 | +5.1 | -4.8 to 15.5 |
| Neuroscience | 13.2 | 15.5 | +2.3 | -6.8 to 10.8 |
| All fields | 12.0 | 15.0 | +2.9 | -2.5 to 8.3 |

Basis: 19,825 primaries; the unit is the antibody.

Every field’s two period cells combine, by design weight, back to the figure the paper prints for that field; the building script refuses to emit anything unless all sixteen cells do.

#### The four tests

One design-based logistic regression per measure, the outcome on period adjusted for field, cluster-robust by paper. Steps are modelled at step level with protocols clustered in papers. Four descriptive comparisons, reported whatever they show, with no correction for multiplicity.

| Measure | Odds ratio, later period | 95% interval |
|---|---|---|
| Fully reproducible, essential-steps rule | 1.03 | 0.58 to 1.81 |
| Steps specified | 1.15 | 0.98 to 1.34 |
| Primary antibodies identified | 1.85 | 1.24 to 2.76 |
| Primary antibodies with a resolvable RRID | 1.37 | 0.78 to 2.40 |

**A note on these odds ratios.** Two things limit them. For steps specified the bootstrap interval on the change excludes zero while the odds ratio’s interval includes one; the two use different variance approaches, the bootstrap resampling papers within the strata and the regression clustering by paper without the stratification. And the fitting routine reports that its cluster-robust covariance is not fully supported together with frequency weights. The changes and their bootstrap intervals above are the paper’s own approach and are what the text reports; these odds ratios are given as descriptive effect sizes.

### Supplementary figures

**Table S18.** Every sensitivity analysis, side by side

| Analysis | All complete, % [95% CI] | Reproducible, % [95% CI] |
| --- | --- | --- |
| Essential-steps rule (primary) | 13.4 [11.3 to 15.5] | 7.9 [6.1 to 9.6] |
| Buffer rules | 14.3, no interval computed | 8.1, no interval computed |
| Supplements read only | 13.4 [11.1 to 15.5] | 8.1 [6.3 to 9.9] |
| Buffer rules and supplements read only | 14.5 [12.1 to 16.8] | 8.3 [6.5 to 10.2] |
| Pooled by population weight | not computed | 8.1 [6.2 to 10.1] |

*Note.* Each row is one analysis of the whole corpus, field-balanced, as a percentage of the 1,190 papers that can be scored. Intervals are the stratified cluster bootstrap, 2,000 replicates, seed 20261204, resampled within the 28 strata. The primary row is the paper’s headline analysis; the rest change one thing each and are not alternative results.

**All complete** is every protocol in the paper is complete; **Reproducible** is that and every primary antibody identified.

Two cells carry no interval because none was computed: the buffer-rule row was computed as point estimates, without a bootstrap, and the population-weighted pooling was computed for full reproducibility only.

Across these analyses full reproducibility ranges from 7.9 to 8.3 per cent and stays below one paper in ten.

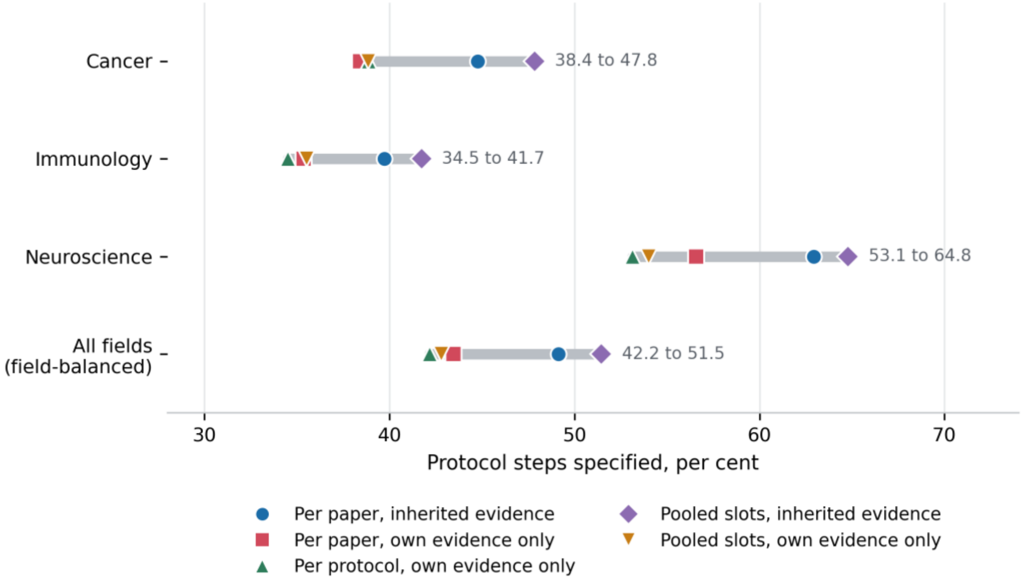


**Figure S1.** The five estimators of the share of protocol steps specified, shown for each field and for the field-balanced mean. The grey bar behind each row is the span between the lowest and the highest estimator for that field, so the width of the bar is the whole of the estimator-choice sensitivity: cancer 38.4 to 47.8, immunology 34.5 to 41.7, neuroscience 53.1 to 64.8, all fields 42.2 to 51.5. The ordering of the fields does not change under any estimator, and neuroscience is above the other two under all five. Every estimator pairs a unit, the paper or the protocol or the pooled slot, with an evidence rule, inherited or own evidence only; per protocol with inherited evidence is not estimated, so there are five rather than six.
